# Zn²⁺-dependent substrate expansion of a *Klebsiella pneumoniae* Inositol monophosphatase reveals tyrosine phosphatase like activity

**DOI:** 10.64898/2026.12.19.775441

**Authors:** Abinash Kumar Jena, Vinay Kumar Yadav, Sudipta Bhattacharyya

## Abstract

Inositol monophosphatases (IMPases) are a family of metal ion dependent phosphatases with a conserved catalytic core. However, the extent to which the catalytic metal influences substrate specificity is not clear. Here, we describe the biochemical and structural characterization of KpnIMPase II of *Klebsiella pneumoniae*. This enzyme shows the expected features of a canonical IMPase, including Mg²⁺-dependent hydrolysis of D-myo-inositol-1-phosphate (IPD), sensitivity to Li⁺, and a conserved IMPase catalytic centre. In addition to its canonical activity, KpnIMPase II displayed broader phosphatase activity in the presence of Zn²⁺, with the ability to hydrolyze IPD, L-tyrosine phosphate (Tyr-p), and *p*-nitrophenyl phosphate (pNPP). The kinetic and Zn²⁺-dependence profiles of IPD and Tyr-p hydrolysis were completely different, which suggests that the effect of Zn²⁺ is not limited to simple replacement of Mg²⁺ at the catalytic site but is associated with changes in substrate utilization.

To understand the structural basis of this activity, we determined crystal structures of KpnIMPase II in complex with IPD (PDB ID: **44LX**), Tyr-p (PDB IDs: **26ZP**, **27DO**), and pNPP (PDB ID: **27DJ**). Despite their chemical differences, all three phosphomonoester substrates occupy the same conserved metal-associated phosphate-binding region of the active site. Tyr-p was consistently observed within the catalytic cleft in two independent crystal forms. In addition, an extended PEG molecule positioned near the Tyr-p-binding region in PDB **26ZP** indicated an open route from the active site toward the protein surface, raising the possibility that the cleft can accommodate larger phosphotyrosine-containing substrates. Overall, our biochemical and structural results show that Zn²⁺ can broaden the substrate profile of KpnIMPase II beyond its conventional IMPase activity and provide a structural explanation for its Tyr-p phosphatase-like activity.

## 1. Introduction

Inositol monophosphatases (IMPases) are a family of **Mg²⁺-dependent, Li⁺-sensitive phosphatases** that are widely distributed across bacteria, archaea and eukaryotes. They possess a conserved catalytic architecture despite considerable sequence variation **^[1–3]^**. Structural studies have shown that the IMPase active site contains multiple metal-binding sites and that the mobile loop contributes to the organization of the catalytic centre **^[2,3,8]^**. Despite this conserved metal-dependent catalytic framework, IMPase homologues exhibit considerable variation in substrate specificity. In addition to D-myo-inositol-1-phosphate, members of the family have been shown to hydrolyze other phosphorylated metabolites, including **fructose-1,6-bisphosphate** and **NADP(H) ^[4–7]^**.

IMPase homologues in bacteria are not restricted to a single cellular role and have been linked to a range of biological processes. In *Mycobacterium tuberculosis*, IMPase is linked to inositol biosynthesis and SuhB proteins from *Escherichia coli* and *Pseudomonas aeruginosa* have been linked to RNA-related functions and the regulation of virulence-associated processes **^[9–12]^**. The IMPase family members are known to have inositol-1-phosphatase activity but also have a broader array of phosphorylated substrates. Archaeal IMPase proteins, for example, have been reported to exhibit fructose-1,6-bisphosphatase (**FBPase**) activity **^[4–6]^** as well as **NADP(H)** phosphatase activity **^[7]^**. Further evidence for this catalytic versatility comes from structural studies of the Staphylococcal IMPase homologue SAS2203 (SaIMPase-I), which revealed that NADP(H) can be accommodated within the conserved IMPase catalytic site, providing a structural basis for its ability to recognize substrates beyond inositol-1-phosphate **^[13,14]^**.

IMPase catalysis is critically dependent on divalent metal ions, with structural studies identifying multiple metal-binding sites within the active centre and highlighting the role of the mobile loop in metal coordination and Li⁺ sensitivity **^[2,3,8]^**. Li⁺ inhibition has also been associated with interactions at these metal-binding sites **^[15]^**. Although the contribution of metal ions to IMPase structure, catalysis, and inhibition has been extensively investigated, whether the identity of the catalytic metal can reshape substrate utilization remains poorly understood. An earlier study of bovine brain myo-inositol-1-phosphatase showed that Mg²⁺ supported myo-inositol-1-phosphate hydrolysis, whereas Zn²⁺ promoted activity toward p-nitrophenyl phosphate and L-phosphotyrosine **^[16]^**. While this finding points to a possible link between the catalytic metal and substrate utilization, it was observed in a mammalian enzyme and does not establish whether the same phenomenon occurs in bacterial IMPase homologues. More specifically, it remains unknown whether changing the catalytic metal can redirect substrate specificity while preserving the canonical IMPase activity.

The hydrolysis of L-phosphotyrosine by mammalian myo-inositol-1-phosphatase suggests that phosphotyrosine can be accommodated within the IMPase active site. Tyrosine phosphorylation is also an established regulatory mechanism in bacteria and has been associated with several cellular processes, including cell-surface polysaccharide biosynthesis **^[17,18]^**. One well-characterized example is the Wzc/Wzb system of *Escherichia coli*, in which Wzc functions as a tyrosine kinase and Wzb acts as the corresponding phosphotyrosine phosphatase **^[18]^**. A similar role for tyrosine phosphorylation has been seen in *Klebsiella pneumoniae*; phosphoproteomic analysis of the NTUH-K2044 strain identified numerous tyrosine-phosphorylated proteins which are associated with capsular polysaccharide biosynthesis and provided evidences linking this modification to its virulence **^[19]^**. These observations make phosphotyrosine an interesting substrate to consider when examining the functional diversity of bacterial IMPase homologues.

*Klebsiella pneumoniae* is a clinically important Gram-negative pathogen with considerable genomic and phenotypic diversity **^[20–22]^**. The genome of *K. pneumoniae* MGH 78578 contains three IMPase orthologues, namely KpnIMPase I (KPN_00630), KpnIMPase II (KPN_04453), and KpnIMPase III /SuhB (KPN_02865). Among these, we focused on KpnIMPase II (KPN_04453) to investigate whether the identity of the catalytic metal can influence substrate specificity and enable the utilization of alternative phosphorylated substrates.

Here, we present the biochemical and structural characterization of KpnIMPase II. KpnIMPase II retains Mg²⁺-dependent inositol monophosphatase activity and displays an expanded phosphatase substrate profile in the presence of Zn²⁺, including activity toward L-phosphotyrosine. Crystal structures of KpnIMPase II in complex with D-myo-inositol-1-phosphate (IPD), L-phosphotyrosine (Tyr-p), and p-nitrophenyl phosphate (pNPP) further reveal how these phosphate-containing substrates are accommodated within the conserved catalytic centre. Together, these findings provide structural and biochemical evidence that the catalytic metal can modulate substrate utilization in a bacterial IMPase.

## 2. Materials and methods

### 2.1 Sequence analysis

The amino acid sequence of KpnIMPase II (KPN_04453) was retrieved from the UniProt database (UniProt ID: A6TGX4) **^[23]^**. Structurally characterized homologs belonging to the IMPase superfamily were selected from the Protein Data Bank (PDB) **^[24]^**. Multiple sequence alignment was performed using ClustalW **^[25]^**, and the resulting alignment was analysed and rendered using ESPript 3.2 **^[26]^**. For comparative analysis, the sequences of KpnIMPase I (A6T659), KpnIMPase II (A6TGX4), and KpnSuhB (A6TCF4) from *Klebsiella pneumoniae* MGH 78578 were similarly aligned.

### 2.2 Cloning

The open reading frame (ORF) corresponding to KpnIMPase II (Kpn04453) was PCR amplified using Pfu DNA polymerase and gene-specific primers synthesized by Eurofins Genomics. The forward primer, 5′-ATATATGAATTCATGACGGAAGCACAACGAGAG-3′, containing an **EcoRI** recognition site, and the reverse primer, 5′-ATATATAAGCTTTCATTTCGCCAGCAGGGCG-3′, containing a **HindIII** recognition site, were used for amplification. The PCR-amplified DNA was subsequently double digested with EcoRI and HindIII and cloned into the corresponding sites of the expression vector **pET28a**, in frame with a sequence encoding six consecutive histidine residues at the N-terminus. The recombinant plasmid was subsequently transformed into *Escherichia coli* Rosetta (DE3) cells and subsequently selected on chloramphenicol -kanamycin plates.

### 2.3 Overexpression and purification

The positive clone harbouring the desired construct was grown in 4 L LB medium supplemented with **50 µg mL⁻¹ kanamycin and 34 µg mL⁻¹ chloramphenicol** at 310 K until the OD₆₀₀ reached approximately 0.6. Protein expression was induced with 0.2 mM of Isopropyl β-D-1-thiogalactopyranoside (IPTG), and the culture was grown for a further 4 h at 310 K. The cells were subsequently harvested by centrifugation at **10,000 × g for 10 min,** and the cell pellet was resuspended in buffer A (10 mM Tris–Cl pH 8.0, 300 mM NaCl and 10 mM imidazole) containing 10% glycerol. The suspension was lysed by ultrasonication on ice and the lysate was centrifuged at 22 000g for 40 min. The resulting supernatant was loaded onto a Ni–NTA column (Cytiva) pre-equilibrated with buffer A. The target protein was eluted using increasing concentrations of imidazole (10mM to 300 mM) in elution buffer (10 mM Tris–Cl pH 8.0, 300 mM NaCl, 10% glycerol and varying concentration of Imidazole). The eluted fractions from each different gradient of Imidazole were analysed by **12% SDS–PAGE**, and fractions containing target KpnIMPase II were further subjected to gel-filtration chromatography.

The pooled protein was further purified by gel-filtration chromatography using a **HiLoad 16/600 Superdex 75 PG** (Cytiva) column on an AKTA Start Purification system (Cytiva). For subsequent biochemical characterization, the column was equilibrated with gel-filtration buffer containing 10 mM Tris–Cl pH 7.4, 100 mM NaCl, and 5 mM DTT. The fractions corresponding to the major peak at λmax = 280 nm were collected, pooled, and analyzed by 12% SDS–PAGE to verify protein purity. The purified protein was subsequently stored at −80 °C. This stored protein was used later in corresponding phosphatase enzyme assays. To determine the oligomeric state of KpnIMPase II in solution, the column was calibrated using globular protein molecular-weight standards comprising bovine serum albumin (66 kDa), carbonic anhydrase (29 kDa) and cytochrome *c* (12.4 kDa) which had retention volumes of 53.41, 74.78 and 88.87 ml respectively.

### 2.4 Phosphatase activity assessment of KpnIMPase II

Phosphatase activity was quantified by measuring inorganic phosphate released from the substrate using a Malachite Green colorimetric assay. The standard Mg²⁺-dependent IPD phosphatase assay was performed in 200 μl containing 0.25 μM KpnIMPase II, 10 mM Tris–Cl pH 7.4, 100 mM NaCl, 250 μM D-myo-inositol-1-phosphate (IPD), and 10 mM MgCl_2_. Reactions were initiated by addition of enzyme and incubated for 2 min. Malachite Green reagent 50 μl was added to the reaction mixture and incubated for 15 min in the dark. The mixture was then diluted to a final volume of 1 ml with Milli-Q water, and 200 μl of the diluted sample was transferred to a 96-well microplate. Absorbance was measured at 620 nm using a Multiskan FC Microplate Photometer (Thermo Scientific). The amount of released inorganic phosphate was quantified using a phosphate standard curve, and enzyme activity was calculated from the amount of phosphate released. Enzyme-free and substrate-free controls were included in each experiment.

Steady-state kinetics were determined by varying IPD concentration, and the initial velocities were fitted to the Michaelis–Menten equation to determine *K*m and *V*max. Mg²⁺ dependence was determined by varying MgCl_2_ concentration and fitting the activity data to the Hill equation. Li⁺-dependent inhibition was assessed by varying LiCl concentration, and IC₅₀ values were determined by nonlinear regression. Substrate specificity was evaluated using the different phosphate-containing substrates at 250 μM. The effects of different metal ions on Mg²⁺-supported and metal-ion-dependent IPD hydrolysis were determined using 10 mM of the respective metal ions. The pH dependence of phosphatase activity was measured over the different pH range (5.0 to 10.0).

Zn²⁺-dependent phosphatase activity was subsequently characterized using IPD, Tyr-p, and pNPP in 10 mM HEPES pH 6.5, containing 100 mM NaCl and 0.25 μM KpnIMPase II. Substrate specificity was evaluated at 300 μM substrates, followed by steady-state kinetic analysis of IPD, Tyr-p, and pNPP using varying substrate concentrations. Initial velocities were fitted to the Michaelis–Menten equation to determine *K*m and *V*max. Zn²⁺ dependence was assessed by varying the ZnCl_2_ concentration and fitting the resulting activity profiles to the Hill equation. The effects of Zn²⁺ concentration, LiCl, and other metal ions were examined under the respective Zn²⁺-dependent assay conditions, and IC₅₀ values were determined by nonlinear regression where applicable. The pH dependence of Zn²⁺-dependent phosphatase activity was determined over the different pH range [5.0 – 9.0].

A control assay was carried out for each set of experiments and was devoid of either enzyme or substrate. All experiments were performed in triplicate, and data are presented as **mean ± SD (n = 3)**. Where applicable, statistical significance was determined using **one-way ANOVA followed by Dunnett’s multiple-comparisons test**, with **p < 0.05** considered statistically significant.

### 2.5 Crystallization of KpnIMPase II

For crystallization, the protein after Ni-NTA was subjected to a gel-filtration chromatography using gel-filtration buffer (10 mM Tris–Cl pH 8.0, 100 mM NaCl, 10 mM MgCl_2_, and 2 mM DTT). The purified protein was concentrated to 50mg ml^-1^ using 10kDa Amicon Filter (SIGMA).

Crystallization conditions for KpnIMPase II were screened with Crystal Screen (CS) and Index Screen (Hampton Research) crystallization sparse matrix solutions. The crystals were grown at room temperature (298 K). Rough screening was done using sitting drop method on 96 well Intelli-Plate (Art Robbins Instruments) by mixing equal volume of protein sample (50 mg ml^-1^) with crystallization sparse matrix solutions. Among several conditions, A8 condition (0.1 M sodium acetate trihydrate pH 4.5, 3.0 M Sodium chloride) from Index shows promising crystal features upon initial screening trials. This condition was then taken further for fine crystallization screening. Fine crystallization screening was performed on 24-well Linbro plates (Hi-Media) by using hanging drop vapor diffusion method. Drops were casted on siliconized glass coverslip by mixing 2μl of concentrated protein sample (50 mg ml^-1^) with 2μl of reservoir solution of fine screening conditions. Crystals appeared within 96-h of incubation at room temperature (298K). After necessary optimization of pH, salt concentration, diffraction quality crystals were obtained from 0.1 M sodium acetate trihydrate pH 5.0 and 3.0 M NaCl condition, which was diffracted at high resolution. The crystals were directly flash-cooled in liquid nitrogen for X-ray diffraction data collection.

### 2.6 Cocrystallization of KpnIMPase II with myo-Inositol-1-phosphate (IPD)

For Co-crystallization, the protein after Ni-NTA was subjected to a gel-filtration chromatography using gel-filtration buffer (10 mM Tris–Cl pH 8.0, 100 mM NaCl, 10 mM CaCl_2_, and 2 mM DTT). The purified protein was concentrated to 32 mg ml^-1^ and incubated with 11 mM IPD (approximately 10-fold molar excess) prior to crystallization. Crystallization screening was performed following the general procedure described above using Crystal Screen and Index Screen (Hampton Research). The Index Screen condition H4, containing 0.2 M ammonium citrate tribasic pH 7.0 and 20%PEG 3350, produced promising crystals and was selected for further optimization.

Fine crystallization screening was performed using hanging drop vapor diffusion method by mixing 2 μl of the KpnIMPase II –IPD complex (1:10 IMPase II to IPD molar ratio) with 2 μl of the corresponding reservoir solution. Crystals appeared within 96–128 h of incubation at room temperature (298 K). Following optimization of the pH and PEG 3350 concentration, diffraction-quality crystals were obtained from 0.15 M ammonium citrate tribasic pH 8.0 and 20%PEG 3350 and were subsequently used for high-resolution X-ray diffraction data collection. Prior to data collection, the crystals were soaked for 1 min in a cryoprotectant solution (0.1 M HEPES pH 8.0, 100 mM CaCl_2_, 18% PEG 3350, and 50 mM IPD) followed by flash-cooling in liquid nitrogen.

### 2.7 Cocrystallization of KpnIMPase II with L-Phosphotyrosine (Tyr-p)

The purified protein was concentrated to 32 mg ml^-1^ and incubated with 18 mM L-Tyrosine phosphate (Tyr-p) (≃16-fold molar excess) prior to crystallization. Crystallization screening was performed following the general procedure described above using Crystal Screen and Index Screen (Hampton Research). The Index Screen condition D9, containing 0.1 M Tris pH 8.5 and 25%PEG 3350, produced promising crystals and was selected for further optimization.

Fine crystallization screening was performed using hanging drop vapor diffusion method by mixing 2 μl of the KpnIMPase II - Tyr-p complex (1:16 IMPase II to Tyr-p molar ratio) with 2 μl of the corresponding reservoir solution. Crystals appeared within 144-192 h of incubation at room temperature (298 K). Following optimization of the pH and PEG 3350 concentration, diffraction-quality crystals were obtained from 0.1 M Tris–Cl pH 9.0 and 20% PEG 3350. Prior to data collection, these crystals were soaked for 1 min in a solution containing 0.1 M Tris–Cl pH 9.0, 20% PEG 3350, 40 mM Tyr-p, and 5% glycerol, followed by flash-cooling in liquid nitrogen.

### 2.8 Cocrystallization of KpnIMPase II with p-Nitrophenyl phosphate (pNPP)

The purified protein was concentrated to 46 mg ml^-1^ and incubated with 100 mM p-Nitrophenyl phosphate/pNPP (≃ 90-fold molar excess) prior to crystallization. Crystallization screening was performed following the general procedure described above using Crystal Screen and Index Screen (Hampton Research). The Index Screen condition D9, containing 0.1 M Tris pH 8.5 and 25%PEG 3350, produced promising crystals and was selected for further optimization.

Fine crystallization screening was performed using hanging drop vapor diffusion method by mixing 2 μl of the KpnIMPase II –pNPP complex (1:90 IMPase II to pNPP molar ratio) with 2 μl of the corresponding reservoir solution. Crystals appeared within 84-96h of incubation at room temperature (298 K). Following optimization of the pH and PEG 3350 concentration, diffraction-quality crystals were obtained from 0.1 M Tris–Cl pH 8.0 and 22% PEG 3350. Prior to data collection the crystals were cryoprotected using 0.1 M Tris–Cl pH 8.0, 22%PEG 3350, and 10% glycerol followed by flash-cooling in liquid nitrogen.

### 2.9 X-ray diffraction data collection, processing, structure determination and refinement

Crystals diffracted with a single wavelength (λ _X-ray_= 0.978930 Å) X-ray beam at PX-BL21 beamline facility at Indus-2 synchrotron radiation source, Raja Ramanna Centre for Advanced Technology (RRCAT), Indore, India.**^[27]^** Diffraction datasets were collected using monochromatic X-rays (λ = 0.978930 Å) and a MARCCD 225 (Rayonix) detector under a continuous stream of liquid nitrogen at 100 K, with an oscillation range of 1° per frame. Dataset-specific parameters, including the number of frames collected and detector distance, are summarized in **Table 2**.

The diffraction dataset was reduced, indexed and integrated with XDS software package (BUILT = 20240712).**^[28]^** The reduced diffraction data were subsequently subjected to point-group and space-group analysis using POINTLESS **^[29]^**, followed by scaling and merging using SCALA **^[29]^** within the CCP4 suite (Version 9.0.009). **^[30]^** The number of protein molecules in the asymmetric unit was estimated using the Matthews coefficient. **^[31]^** Phasing was performed by Molecular replacement using Phaser MR **^[32]^** within the CCP4 suite, with the AlphaFold-predicted model**^[36]^** of KpnIMPase II (UniProt: A6TGX4) used as the template. The model obtained after phasing was subjected initially to rigid-body refinement followed by restrained refinement using REFMAC5 within the CCP4 suite.**^[33]^** Final refinement and optimization of the structural model were performed using Phenix (Version 2.1-6048).**^[34]^** and visualization was performed using Coot (Version 0.9.8.95). **^[35]^** Finally, the refined structures were stereochemically validated and deposited in the Protein Data Bank (PDB) under accession codes **9XQA** (apo KpnIMPase II), **44LX** (KpnIMPase II – IPD), **26ZP and 27DO** (KpnIMPase II –Tyr-p), and **27DJ** (KpnIMPase II –pNPP). Data-collection and refinement statistics for the apo and ligand-bound KpnIMPase II structures are summarized in **Table 2**. All of the structural representations were prepared using PyMOL **^[37]^**.

## 3. Results

### 3.1 Multiple sequence alignment reveals conserved IMPase-like catalytic features in KpnIMPase II

Multiple sequence alignment of KpnIMPase II (UniProt ID: A6TGX4) from *Klebsiella pneumoniae* subsp. *pneumoniae* MGH 78578 with structurally characterized members of the IMPase superfamily showed 26–36% sequence identity across the selected homologs, with the highest identity observed for the IMPase from *Zymomonas mobilis* (36.10%) [**Fig. 1**]. Despite the moderate overall sequence identity, the residues forming the characteristic IMPase catalytic region were well conserved. KpnIMPase II contained the canonical **DPxDGT** motif (D81– P82–V83–D84–G85–T86), together with the conserved residues involved in metal coordination [**Fig. 1**].

**Fig. 1.**
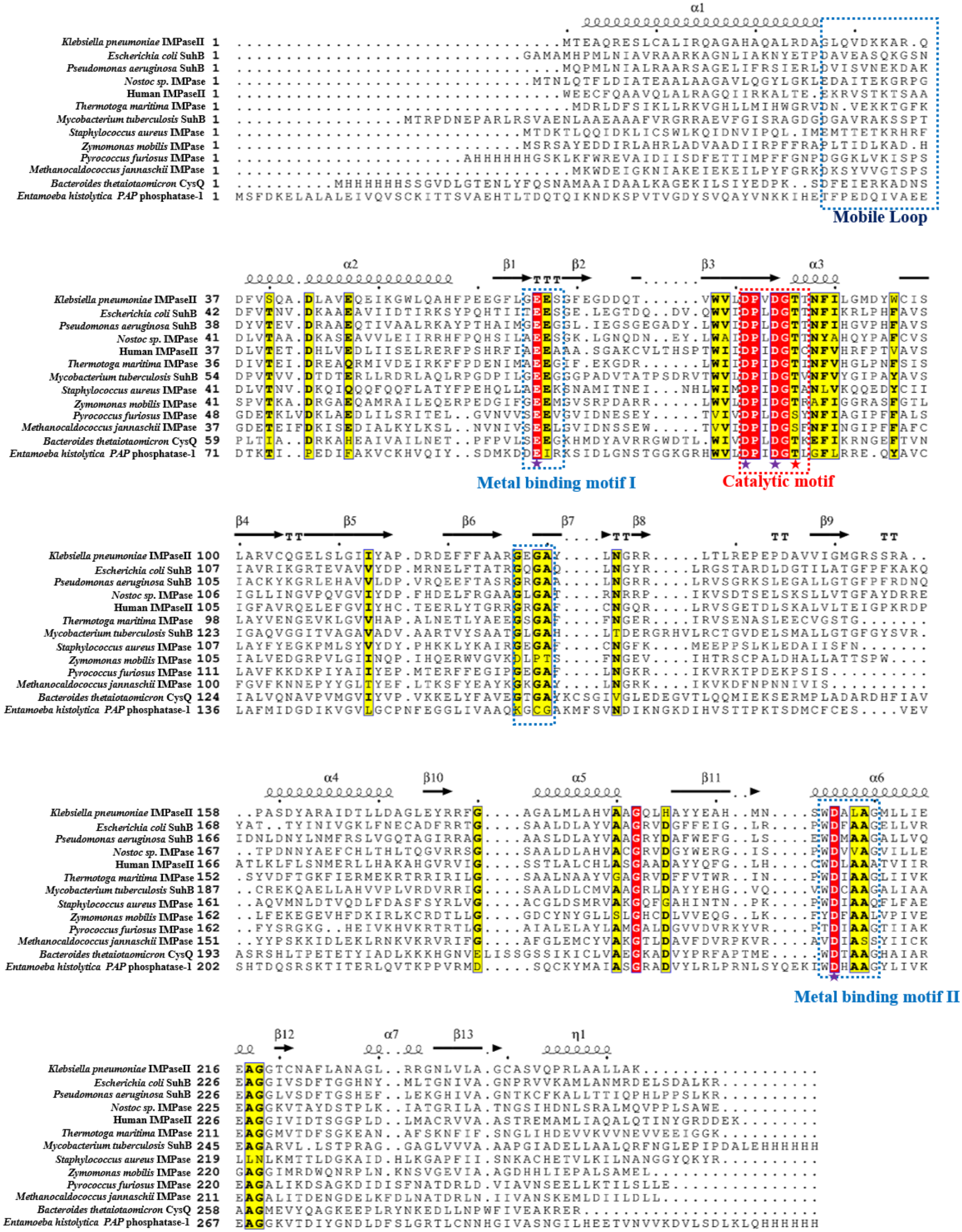
Sequence conservation of KpnIMPase II with structurally characterized IMPase homologs: Multiple sequence alignment of KpnIMPase II with structurally characterized IMPase/SuhB homologs from different organisms. The aligned structures include *Zymomonas mobilis* (PDB ID: **4N8I**), *Escherichia coli* (**6IB7**), *Pseudomonas aeruginosa* (**9J90**), *Anabaena* (*Nostoc*) (**5ZHH**), *Thermotoga maritima* (**2P3N**), *Mycobacterium tuberculosis* (**2Q74**), *Bacteroides thetaiotaomicron* (**3B8B**), *Homo sapiens* IMPase2 (**2FVZ**), *Pyrococcus furiosus* (**1XI6**), *Methanocaldococcus jannaschii* (**1DK4**), *Staphylococcus aureus* (**5EYG**), and *Entamoeba histolytica* (**4HXV**). The conserved **DPxDGT** catalytic motif is highlighted by a red box. Conserved residues involved in metal binding are marked by blue asterisks, whereas the conserved threonine residue involved in activation of the catalytic water molecule is marked by a red asterisk. The mobile loop is enclosed by a blue dashed box. The alignment was performed using ClustalW **^[25]^** and analyzed and rendered using **ESPript 3.2**.**^[26]^**

The threonine residue associated with activation of the catalytic water molecule was also retained.The mobile-loop region was also identifiable in the alignment, although its sequence varied among the IMPase homologs examined. Thus, the sequence of KpnIMPase II retained the principal catalytic features of the IMPase family. *K. pneumoniae* MGH 78578 contains three IMPase-like proteins: KpnIMPase I (UniProt ID: A6T659), KpnIMPase II (A6TGX4), and KpnIMPase III /SuhB (A6TCF4). Alignment of these three proteins showed conservation of the active-site region containing residues involved in metal binding and catalysis [**Supplementary Fig. S1**]. In contrast, sequence differences were observed in regions corresponding to the AR2-interaction region identified in SuhB. This comparison places KpnIMPase II within the conserved catalytic framework of the *K. pneumoniae* IMPase family while highlighting sequence differences outside the core active site.

### 3.2 Purification and oligomeric characterization of KpnIMPase II

KpnIMPase II was obtained as a purified protein, with SDS–PAGE showing a single major band at approximately 28 kDa [ **Supplementary Fig. S2A**]. In SEC the protein eluted as a peak at 62.23 ml [ **Supplementary Fig. S2B**]. Based on the column calibration, it corresponded to a molecular mass of 46kDa. The elution profile therefore placed KpnIMPase II near mass (∼56 kDa) indicating a predominantly dimeric or dimer-like species, in solution.

### 3.3 Biochemical characterization of KpnIMPase II

Like other members of the IMPase family, KpnIMPase II exhibited Mg²⁺-dependent phosphatase activity toward D-myo-inositol-1-phosphate (IPD). Steady-state kinetic analysis showed a typical Michaelis–Menten saturation profile, with *K_m_* **(75 ± 3.0 μM)** and *V*_max_ **(36.89 ± 2.3 μmol min⁻¹)** [**Fig. 2A**] [**Table1**]. The activity increased with increasing Mg²⁺ concentration and reached a maximum at low-millimolar Mg²⁺ concentrations. Hill-equation analysis gave a *k* value **(0.79 ± 0.04 mM**), *V*_max_ **(30.34 ± 0.77 μmol min⁻¹)**, and a Hill coefficient (*n*) **( 0.92 ± 0.04)** [**Fig. 2B**]. At higher Mg²⁺ concentrations, the activity gradually decreased [**Supplementary Fig. S3A**]. The enzyme showed maximal activity at approximately pH 7.5 [**Supplementary Fig. S3B**]. KpnIMPase II was also inhibited by Li⁺, with an **IC₅₀ of** 29.30 mM [Fig. 2C].

**Fig. 2.**
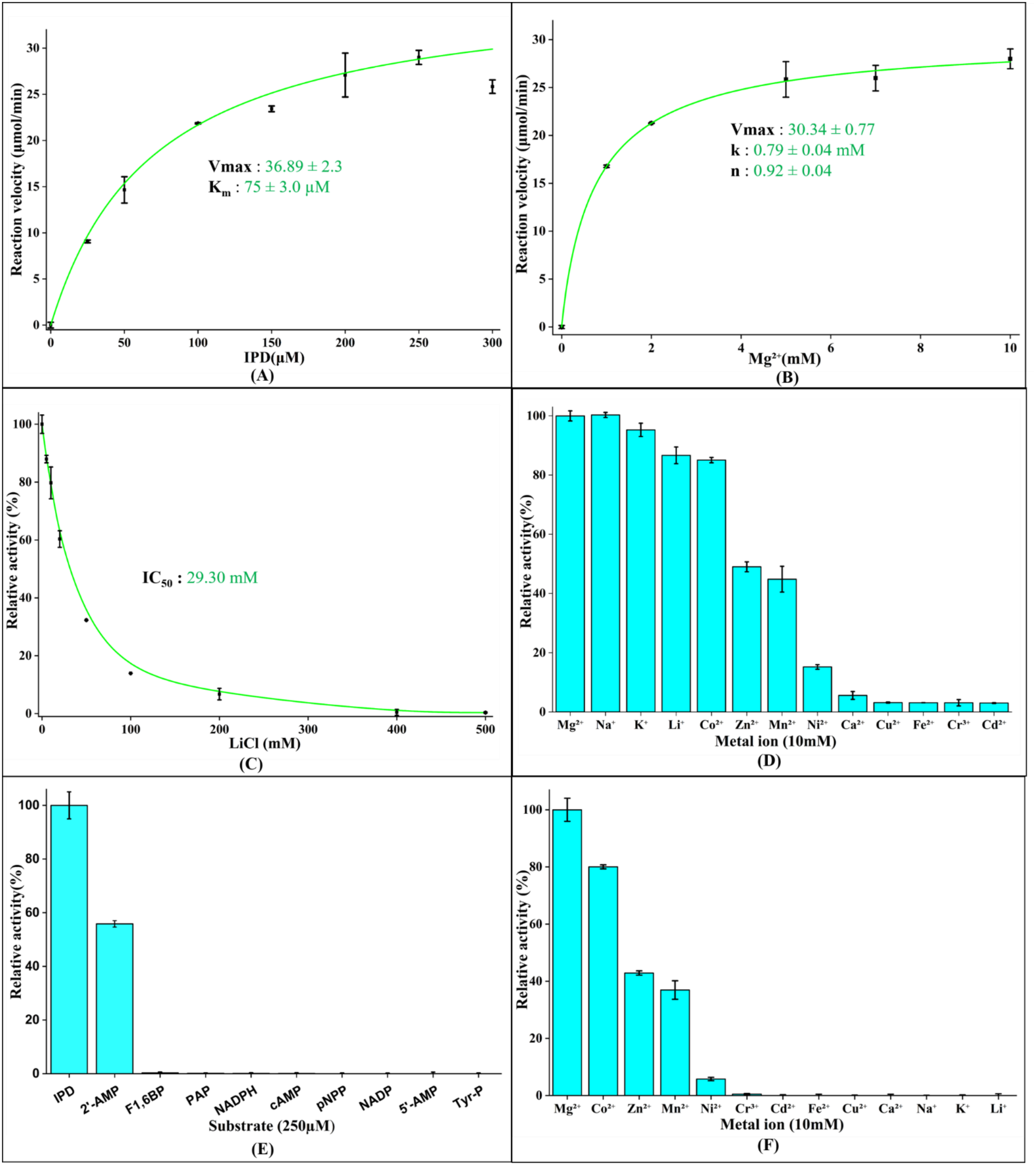
Kinetic characterization of Mg²⁺-dependent IPD hydrolysis by KpnIMPase II. **(A)** Steady-state kinetics of IPD hydrolysis, fitted to the Michaelis–Menten equation; apparent *K*ₘ and *V*ₘₐₓ values are shown. **(B)** Mg²⁺ dependence of IPD hydrolysis, fitted to the Hill equation; apparent *K* and Hill coefficient (*n*) are shown. **(C)** Inhibition of IPD hydrolysis by LiCl; IC₅₀ was determined by nonlinear regression. **(D)** Metal-ion competition: effect of the indicated metal ions (10 mM each) on IPD hydrolysis in the presence of Mg²⁺. **(E)** Substrate specificity of KpnIMPase II toward the indicated phosphate-containing substrates (250 μM each). **(F)** Metal-ion activation of IPD hydrolysis by the indicated metal ions (10 mM each). Data are presented as mean ± SD (*n* = 3). Statistical significance was assessed by one-way ANOVA followed by Dunnett’s multiple-comparison test; *p* < 0.05 was considered significant.

The effect of different metal ions on Mg²⁺-supported activity revealed distinct responses. Ca²⁺, Cu²⁺, Fe²⁺, Cr³⁺, Cd²⁺ and Ni²⁺ strongly inhibited IPD hydrolysis, whereas Zn²⁺ and Mn²⁺ produced moderate inhibition. In contrast, Co²⁺, Na⁺ and K⁺ had little effect on enzyme activity [**Fig. 2D**]. Among the substrates tested, KpnIMPase II showed the highest activity toward IPD, while 2′-AMP was hydrolyzed with ≈ 55% relative activity and the remaining substrates showed negligible activity [**Fig. 2E**].

When tested individually for their ability to support IPD hydrolysis, different metal ions other than Mg²⁺ also supported enzyme activity. Co²⁺, Mn²⁺ and Zn²⁺ supported substantial IPD hydrolysis, and the remaining metal ions showed negligible activity, with Mg²⁺ showing the highest activity [**Fig. 2F**]. Among these metal ions, the ability of Zn²⁺ to support IPD hydrolysis was further investigated.

### 3.4 Zn²⁺-dependent dual phosphatase activity of KpnIMPase II

The Zn²⁺-dependent activity of KpnIMPase II revealed a distinct substrate profile compared with that observed under Mg²⁺-dependent conditions. Among the phosphate-containing substrates tested, the enzyme showed the highest activity toward pNPP, followed by IPD, 2′-AMP and L-tyrosine phosphate (Tyr-p) [**Fig. 3A**]. Activity towards the other substrates was negligible. The ability of KpnIMPase II to hydrolyze both IPD and Tyr-p in the presence of Zn²⁺ prompted further kinetic characterization of these two activities.

**Fig. 3.**
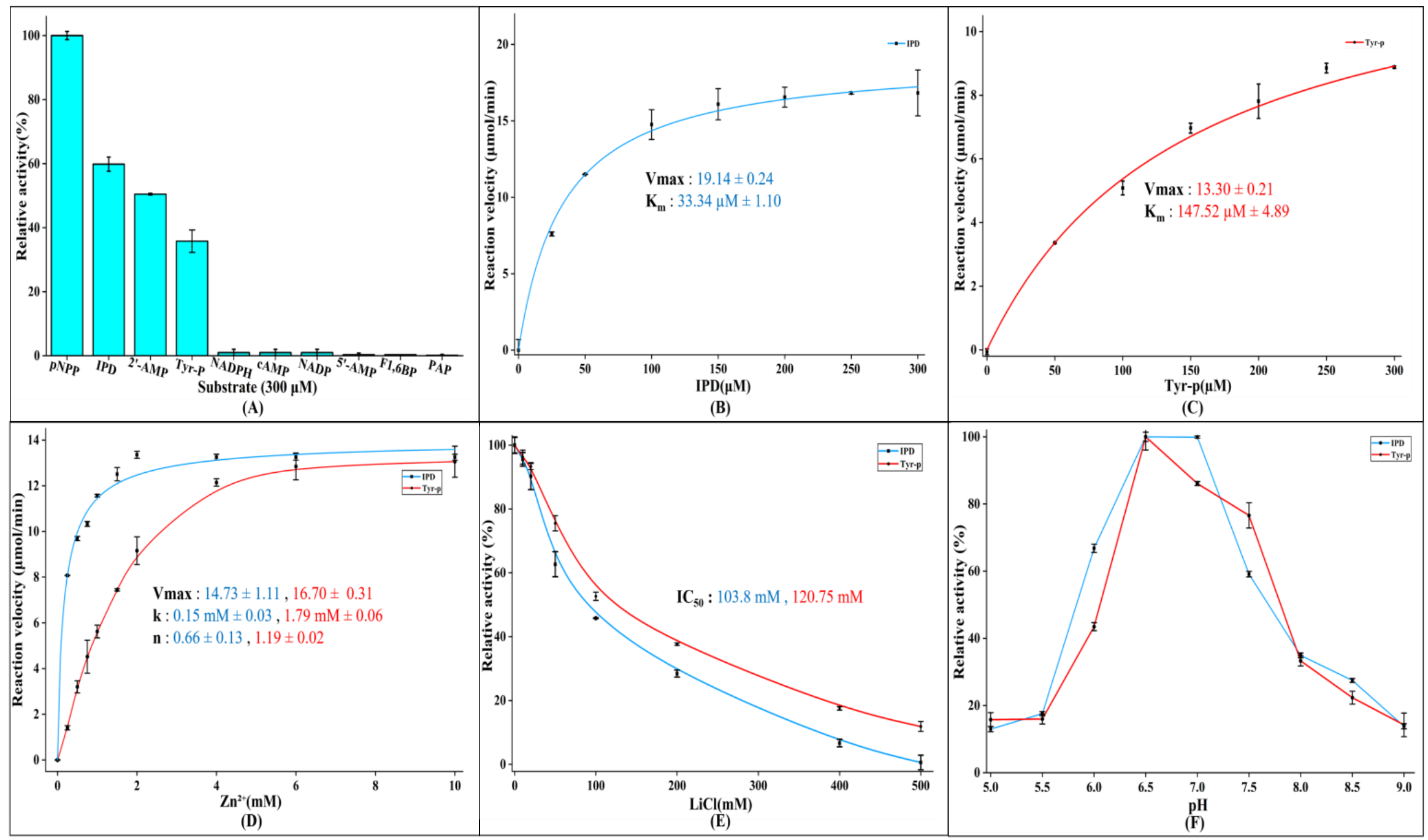
Zn²⁺-dependent dual phosphatase activity of KpnIMPaseII. Zn²⁺-dependent dual phosphatase activity of KpnIMPase II. **(A)** Substrate specificity of KpnIMPase II toward phosphate-containing substrates (300 μM) in the presence of Zn²⁺. **(B)** Steady-state kinetics of IPD hydrolysis fitted to the Michaelis–Menten equation. **(C)** Steady-state kinetics of Tyr-p hydrolysis fitted to the Michaelis–Menten equation. **(D)** Zn²⁺ dependence of IPD and Tyr-p hydrolysis fitted to the Hill equation. **(E)** Effect of LiCl on Zn²⁺-dependent IPD and Tyr-p hydrolysis. IC₅₀ values were 103.8 and 120.75 mM for IPD and Tyr-p, respectively. **(F)** pH dependence of Zn²⁺-dependent IPD and Tyr-p hydrolysis. Data are presented as mean ± SD (**n** = 3); statistical significance was determined by one-way ANOVA followed by Dunnett’s multiple-comparisons test (*p* < 0.05).

Steady-state kinetic analysis showed that Zn²⁺-dependent IPD hydrolysis followed Michaelis–Menten kinetics, with *K_m_*(33.34 ± 1.10 μM) and *V_max_*(19.14 ± 0.24 μmol min⁻¹) [**Fig. 3B**]. Tyr-p hydrolysis similarly followed Michaelis–Menten kinetics, with *K_m_*(147.52 ± 4.89 μM) and *V_max_*(13.30 ± 0.21 μmol min⁻¹) [**Fig. 3C**]. The corresponding kinetic parameters are summarized in **Table 1**.

**Table 1.** Steady-state kinetic parameters of KpnIMPase II with different phosphate-containing substrates under Mg²⁺- and Zn²⁺-dependent conditions. The kinetic parameters of KpnIMPase II were determined using D-myo-inositol-1-phosphate (IPD) in the presence of Mg²⁺ or Zn²⁺, and L-tyrosine phosphate (Tyr-p) and p-nitrophenyl phosphate (pNPP) in the presence of Zn²⁺. *K_m_*, *V_max_*, and *k_cat_*were determined from Michaelis–Menten analysis, and catalytic efficiency was calculated as *k_cat_*/*K_m_*. The Zn²⁺-dependent reactions showed comparable catalytic efficiencies toward IPD and pNPP, whereas Tyr-p exhibited lower catalytic efficiency under the same conditions. For comparison, the catalytic efficiency of Mg²⁺-dependent IPD hydrolysis is also shown. *k_cat_*values were calculated using a total enzyme concentration of 0.25 μM. Values are presented as mean ± SD (n = 3).

| **Metal ion** | **Substrate** | **K<sub>m</sub> (µM)** | **V<sub>max</sub> (µmol min<sup>-1</sup>)** | **k<sub>cat</sub> (s<sup>-1</sup>)** | **k<sub>cat</sub> /K<sub>m</sub> (mM<sup>-1</sup> s<sup>-1</sup>)** |
|---|---|---|---|---|---|
| **Mg<sup>2+</sup>** | **IPD** | 75.00 ± 3.00 | 36.89 ± 2.30 | 2.46 ± 0.15 | 32.79 ± 2.43 |
| **Zn<sup>2+</sup>** | **IPD** | 33.34 ± 1.10 | 19.14 ± 0.24 | 1.28 ± 0.02 | 38.27 ± 1.35 |
| **Zn<sup>2+</sup>** | **Tyr-p** | 147.52 ± 4.89 | 13.30 ± 0.21 | 0.89 ± 0.01 | 6.01 ± 0.22 |
| **Zn<sup>2+</sup>** | **pNPP** | 48.69 ± 5.76 | 27.82 ± 0.90 | 1.85 ± 0.06 | 38.09 ± 4.67 |

**Table 2:** X-ray diffraction data collection and structure refinement statistics^a^. ^a^Values in parentheses refer to the highest resolution shells. ^b^CC_1/2_ = (<*I*^2^> – <*I*>^2^) / (<*I*^2^> – <*I*>^2^) + σ^2^_ɛ_, in which σ^2^_ɛ_ is the mean error within a half-dataset. ^c^*R*_work_ = ∑*h* │*F*_o_ – *F*_c_│ / ∑ *F*_o_ (working set, no σ cut-off applied). ^d^*R*_free_ is the same as *R*_work_, but calculated on the test set of reflections excluded from refinement. ^e^A.U. – asymmetric unit. ^f^Calculated with MolProbity. ^g^Rmsd - root-mean-square deviation from target geometry. ^h^Twinning – Theoretical values of < L >, < L^2^ > for acentric reflections are 0.5, 0.333 respectively for untwinned datasets and 0.375,0.2 for perfectly twinned datasets.

| **Dataset** | **IMPase II** | **IMPase II - IPD** | **IMPase II - Tyr-p** |  | **IMPase II - pNPP** |
|---|---|---|---|---|---|
|  | **Data collection** |  |  |  |  |
| **PDB ID** | 9XQA | 44LX | 26ZP | 27DO | 27DJ |
| **Wavelength [Å]** | 0.9789 | 0.9789 | 0.9789 | 0.9789 | 0.9789 |
| **Temperature [K]** | 100 | 100 | 100 | 100 | 100 |
| **Detector distance (mm)** | 210 | 220 | 200 | 260 | 180 |
| **Frames (n)** | 190 | 225 | 190 | 260 | 240 |
| **Space group** | *P*2<sub>1</sub>2<sub>1</sub>2<sub>1</sub> | *P*6 | *P*2<sub>1</sub>2<sub>1</sub>2<sub>1</sub> | *P6* | *P6* |
|  | **Unit cell parameters** |  |  |  |  |
| **Axes [Å]** | 70.02, 87.92, 90.90 | 138.82,138.82, 49.40 | 69.58,91.33, 92.41 | 137.15,137.15, 48.74 | 139.56,139.56, 51.56 |
| **Angles [°]** | 90.0, 90.0, 90.0 | 90.0, 90.0, 120.0 | 90.0, 90.0, 90.0 | 90.0, 90.0, 120.0 | 90.0, 90.0, 120.0 |
| **Resolution [Å]** | 46.91 - 1.9 (2.00 - 1.9) | 45.69 - 2.76 (2.91 - 2.76) | 47.48 -2.00 (2.11 - 2.00) | 48.74 -2.50 (2.64 -2.50) | 47.43 -2.28 (2.40 -2.28) |
|  | **Reflections** |  |  |  |  |
| **Unique** | 44734 (6264) | 14270 (2065) | 40545 (5836) | 18443 (2677) | 26483 (3837) |
| **Total reflections** | 88879 (8172) | 28531 (5622) | 80941 (5321) | 36877 (5234) | 52949 (5280) |
| **Completeness [%]** | 99.5 (97.2) | 100 (100) | 100 (100) | 100 (100) | 100 (100) |
| **Redundancy** | 7.3 (5.3) | 13.8 (14.0) | 7.7 (7.8) | 16.1 (16.3) | 14.2 (14.9) |
| ***I*/σ(*I*)** | 19.0 (3.6) | 16.6 (3.7) | 14.6 (2.7) | 16.0 (2.9) | 25.6 (10.3) |
| **CC<sub>1/2</sub> [%]<sup>b</sup>** | 99.9 (86.6) | 99.6 (85.3) | 99.8 (81.3) | 99.8 (82.0) | 99.9 (98.8) |
| ***R*<sub>work</sub><sup>c</sup>** | 16.84 (29.05) | 17.06 (22.59) | 16.77 (21.64) | 19.92 (25.28) | 19.80 (26.34) |
| ***R*<sub>free</sub><sup>d</sup>** | 21.07 (29.81) | 21.50 (28.57) | 20.44 (24.68) | 24.37 (32.16) | 22.29 (30.87) |
|  | **Contents of A.U**.<sup>e</sup> |  |  |  |  |
| **Non-H atoms** | 4263 | 3763 | 4237 | 3889 | 3986 |
| **Macromolecules** | 3866 | 3653 | 3971 | 3803 | 3815 |
| **Protein residues** | 502 | 481 | 515 | 497 | 500 |
| **Ligands** | 10 | 48 | 101 | 22 | 38 |
| **Solvent** | 387 | 62 | 165 | 64 | 133 |
|  | **Mean *B* factors** [Å<sup>2</sup>] |  |  |  |  |
| **Wilson** | 23.2 | 42.6 | 24.0 | 37.6 | 24.4 |
| **Average B-Factor** | 31.42 | 49.68 | 31.69 | 51.89 | 30.86 |
| **Macromolecules** | 30.75 | 50.05 | 31.05 | 51.98 | 30.79 |
| **Ligands** | 35.59 | 39.65 | 55.48 | 63.69 | 48.81 |
| **Solvent** | 37.99 | 35.30 | 32.51 | 42.64 | 27.52 |
|  | **Ramachandran plot**<sup>f</sup> |  |  |  |  |
| **Favored [%]** | 98.57 | 97.66 | 99.41 | 98.56 | 99.19 |
| **Outliers [%]** | 0.0 | 0.0 | 0.00 | 0.21 | 0.00 |
|  | **Rmsd**<sup>g</sup> |  |  |  |  |
| **Bond lengths [Å]** | 0.018 | 0.004 | 0.009 | 0.005 | 0.004 |
| **Bond angles [°]** | 1.75 | 0.79 | 1.05 | 0.87 | 0.79 |
|  | **Twinning<sup>h</sup>** |  |  |  |  |
| **L-test<br>< L >, < L<sup>2</sup> >** | 0.50 , 0.33 | 0.37, 0.20 | 0.50 , 0.33 | 0.44,0.27 | 0.49,0.32 |

Further experiments showed that both IPD and Tyr-p hydrolysis increased with increasing Zn²⁺ concentration and gradually reached saturation [**Fig. 3D**]. Hill analysis of the Zn²⁺-dependent activity gave activation constants (*k*) of 0.15 ± 0.03 mM and 1.79 ± 0.06 mM, and Hill coefficients (*n*) of 0.66 ± 0.13 and 1.19 ± 0.02 for IPD and Tyr-p, respectively. The corresponding *V*_max_values were 14.73 ± 1.11 and 16.70 ± 0.31 μmol min⁻¹, respectively.

At higher Zn²⁺ concentrations, however, both activities progressively decreased and approached nearly zero, resulting in a biphasic Zn²⁺-dependent response [**Supplementary Fig. S4A**]. The IC₅₀ values for this high-Zn²⁺-mediated inhibition were 51.72 mM for IPD and 83.75 mM for Tyr-p. Li⁺ showed only weak inhibition of the Zn²⁺-dependent activities, with IC₅₀ values of 103.8 mM for IPD and 120.75 mM for Tyr-p [**Fig. 3E**], considerably higher than the IC₅₀ observed for the Mg²⁺-dependent activity. The pH dependence of the two activities was also distinct from that observed under Mg²⁺-dependent conditions, with both IPD and Tyr-p hydrolysis showing maximum activity at pH 6.5 [**Fig. 3F**]

The effect of different metal ions on Zn²⁺-dependent IPD and Tyr-p hydrolysis was also examined. Co²⁺, Mg²⁺, Zn²⁺ and Mn²⁺ supported substantial IPD hydrolysis, whereas the other metal ions showed negligible activity. In contrast, Zn²⁺ supported the highest Tyr-p hydrolysis, while the other metal ions showed very limited or negligible activity [**Supplementary Fig. S4B, S4C**]. The addition of equimolar metal ions in the presence of Zn²⁺ showed differential effects on IPD and Tyr-p hydrolysis, with Cr³⁺, Cu²⁺ and Fe²⁺ strongly inhibiting both Zn²⁺-dependent activities [**Supplementary Fig. S4D, S4E**]. For IPD hydrolysis, Cd²⁺, Ni²⁺ and Mn²⁺ showed partial inhibition. For Tyr-p hydrolysis, Cd²⁺, Ni²⁺ and Mn²⁺ produced substantial inhibition [**Supplementary Fig. S4D, S4E**].

Because pNPP showed the highest activity among the phosphate-containing substrates tested under Zn²⁺-dependent conditions, its catalytic properties were further characterized [**Supplementary Fig. S5**]. Steady-state kinetic analysis of pNPP hydrolysis gave a *K_m_* (48.68 ± 5.76 μM) and *V_max_* (27.81 ± 0.89 μmol min⁻¹) [**Supplementary Fig. S5A**; **Table 1**]. Increasing Zn²⁺ concentration enhanced pNPP hydrolysis, reaching maximum activity at approximately 10 mM Zn²⁺. At higher Zn²⁺ concentrations, the activity gradually decreased, reaching approximately 68% of the maximum activity at 200 mM Zn²⁺ [**Supplementary Fig. S5B**]. **Supplementary S5C**]. Zn²⁺-dependent pNPP hydrolysis was also strongly affected by competing metal ions. Equimolar Cr³⁺ and Fe²⁺ completely inhibited the activity, whereas Cu²⁺ reduced the activity by approximately 80% [**Supplementary Fig. S5D**]. In the metal-ion activation experiment, Zn²⁺ again showed the highest activity, followed by Co²⁺ and Mn²⁺, while the remaining metal ions showed low or negligible activity [**Supplementary Fig. S5E**]. The pH dependence of pNPP hydrolysis showed maximum activity at pH 6.0, followed by a progressive decrease at higher pH values [**Supplementary Fig. S5F**].

### 3.5 Crystal structure of KpnIMPase II reveals a conserved IMPase/SuhB fold and catalytic architecture

The crystal structure of KpnIMPase II was determined at 1.90 Å resolution (PDB ID: **9XQA**). The structure forms a homodimer consisting of two protomers, Chain A and Chain B, related by a two-fold symmetry axis [**Fig. 4A**]. The dimeric organization is consistent with the size-exclusion chromatography profile, in which KpnIMPase II eluted at approximately 56 kDa (Fig. S2). Each protomer adopts a three-layered α/β/α architecture, with a central predominantly antiparallel β-sheet surrounded by α-helices [**Fig. 4B**]. The β-sheet comprises 13 β-strands (β1–β13), while the helical regions contain eight α-helices (α1–α8) and two short 3₁₀-helical elements (η2 and η3). The monomer has overall dimensions of approximately **47.5 × 42.1 Å**, with the N- and C-termini located on opposite sides of the globular structure. The topology diagram shows the connectivity and relative arrangement of these secondary-structure elements within the monomer [**Fig. 4C**]. A mobile loop is located adjacent to the catalytic cleft and forms part of the active-site region.

**Fig. 4.**
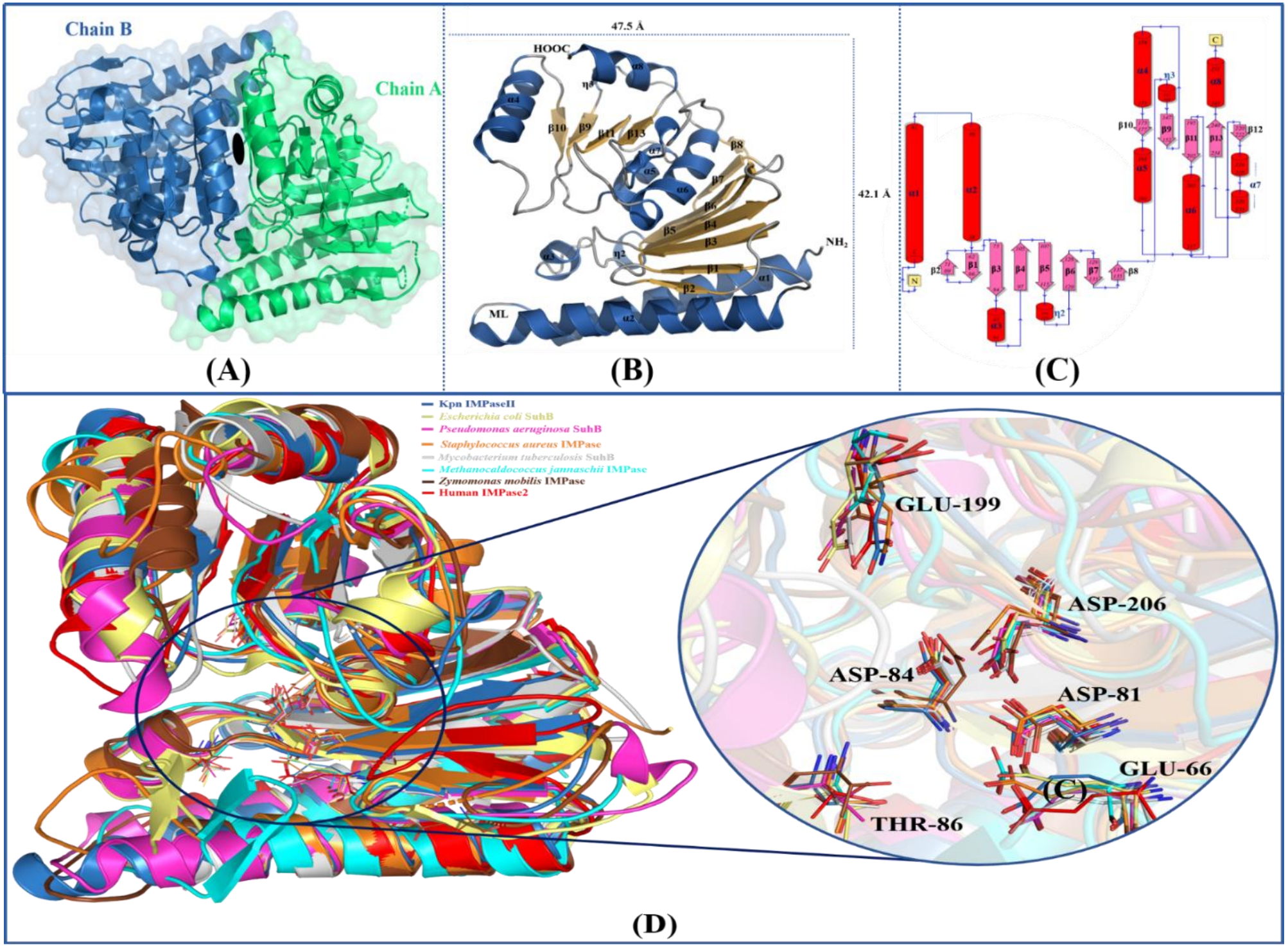
Structural architecture and conservation of the catalytic core of KpnIMPase II. **(A)** Cartoon representation of the **homo-dimeric apo structure** of KpnIMPase II (PDB ID: 9XQA; 1.90 Å resolution), with Chain A (green) and Chain B (blue) enclosed within a semi-transparent molecular surface. The black oval indicates the two-fold symmetry axis. **(B)** Structure of a KpnIMPase II monomer showing the arrangement of secondary structural elements (α1–α8, β1–β13, and η2–η3). The N- and C-termini and overall molecular dimensions (47.5 Å × 42.1 Å) are indicated. **(C)** Topology diagram illustrating the connectivity and organization of secondary structural elements within the KpnIMPase II monomer. **(D)** Structural superposition of KpnIMPase II (dark blue) with homologous IMPase/SuhB structures from *E. coli* (yellow; PDB ID: **6IB7**), *P. aeruginosa* (magenta; PDB ID: **9J90**), *S. aureus* (orange; PDB ID: **5EYG**), *M. tuberculosis* (grey; PDB ID: **2Q74**), *M. jannaschii* (cyan; PDB ID: **1DK4**), *Z. mobilis* (brown; PDB ID: **4N8I**), and human IMPase2 (red; PDB ID: **2FVZ**), showing conservation of the overall fold and catalytic core. The conserved active-site residues Glu66, Asp81, Asp84, Thr86, Glu199, and Asp206 are shown in the magnified inset.

Structural superposition of KpnIMPase II with homologous IMPase/SuhB structures from *E. coli* (PDB ID**: 6IB7**), *P. aeruginosa* (PDB ID: **9J90**), *S. aureus* (PDB ID: **5EYG**), *M. tuberculosis* (PDB ID: **2Q74**), *M. jannaschii* (PDB ID: **1DK4**), *Z. mobilis* (PDB ID: **4N8I**), and human IMPase (PDB ID: **2FVZ**) showed conservation of the overall fold and catalytic-site organization [**Fig. 4D**]. The active-site residues Glu66, Asp81, Asp84, Thr86, Glu199, and Asp206 occupy conserved positions in the superposed structures. Among these residues, Asp81, Asp84, and Thr86 form the conserved **DPxDGT** motif identified in the multiple sequence alignment [**Fig. 1**]. Glu66, Glu199, and Asp206 are positioned around the catalytic cleft, maintaining the conserved arrangement of the catalytic residues [**Fig. 4D**].

### 3.6 Structural basis of IPD binding by KpnIMPase II

To define the structural basis of canonical IMPase activity, the crystal structure of KpnIMPase II in complex with D-myo-inositol-1-phosphate (IPD) was determined at 2.76 Å resolution (PDB ID: **44LX**). The structure forms a homodimer, with one IPD molecule bound in the catalytic cleft of each protomer [**Fig. 5A**]. The structure was refined to **R_work_/R_free_ = 17.1/21.5%**, with the complete data-collection and refinement statistics summarized in [**Table 2**]. The 2mFo–DFc electron-density map contoured at **1.0σ** provides clear density around the bound IPD molecules in both Chain A and Chain B [**Fig. 5B, 5C**]. The average B-factor of IPD was **36.79** Å², lower than that of the surrounding binding pocket (42.54 Å²), giving a ligand-to-pocket B-factor ratio of 0.86, consistent with well-ordered IPD binding.

**Fig. 5.**
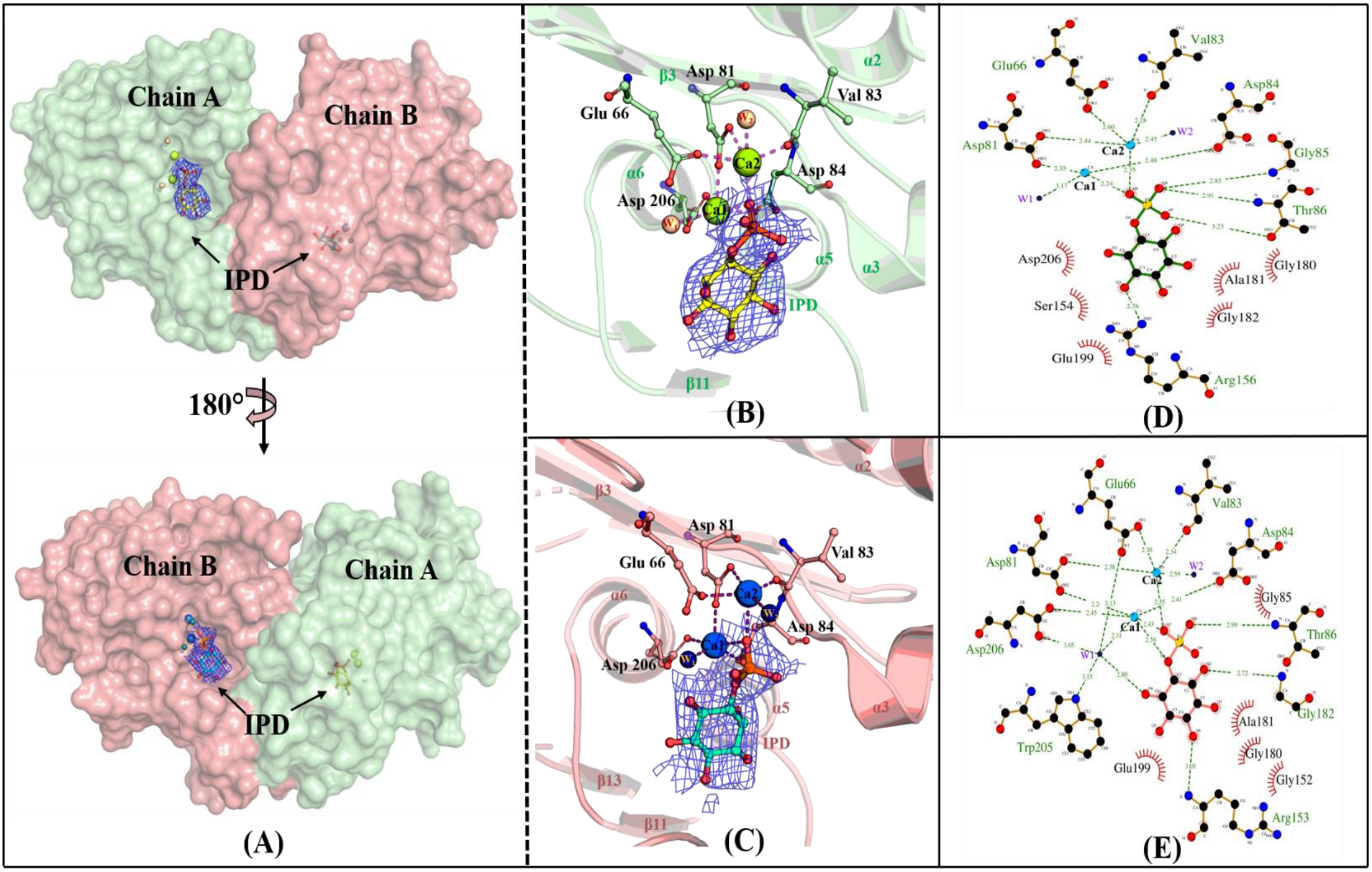
Structural basis of IPD binding by KpnIMPase II. **(A)** Molecular surface representation of the dimeric IPD-bound KpnIMPase II crystal structure (PDB ID: 44LX; 2.76 Å resolution), showing Chain A (green) and Chain B (salmon). IPD molecules bound at the active sites of both chains are indicated. **(B, C)** Close-up views of the IPD-binding pockets in Chain A and Chain B, respectively, showing IPD, active-site residues, Ca²⁺ ions, and water molecules. The 2mFo-DFc electron-density map surrounding IPD is displayed as a blue mesh contoured at 1.0σ. **(D, E)** Two-dimensional interaction diagrams of IPD bound in Chains A and B, respectively, illustrating hydrogen-bonding and metal-mediated interactions with active-site residues, Ca²⁺ ions, and water molecules.

At each active site, the IPD phosphate group is positioned between two Ca²⁺ ions within the conserved catalytic pocket, together with ordered water molecules and the catalytic residues. In Chain A, Ca1 is coordinated by Asp81 Oδ2, Asp84 Oδ1, Asp206 Oδ1, W1, and IPD phosphate O9, whereas Ca2 is coordinated by Glu66 Oε1, Asp81 Oδ1, Val83 Oα, W2, and IPD phosphate O7 and O9. A corresponding coordination arrangement is observed in Chain B. The phosphate group is further stabilized by hydrogen-bonding and water-mediated contacts with residues surrounding the active site [**Fig. 5D, 5E].**

The bound IPD is positioned adjacent to the conserved catalytic residues Glu66, Asp81, Asp84, Thr86, Glu199, and Asp206, with the **DPxDGT** motif (Asp81–Asp84–Thr86) forming a central part of the phosphate-binding environment. Notably, the mobile loop remains in an open conformation in both protomers, leaving the catalytic cleft accessible to IPD.

### 3.7 Crystal structures of Tyr-p bound KpnIMPase II reveal conserved phosphotyrosine recognition and an extended PEG trajectory adjacent to the catalytic site

To define the structural basis of the newly identified Tyr-p phosphatase activity of KpnIMPase II, we determined two independent crystal structures of KpnIMPase II in complex with phosphotyrosine (Tyr-p). Co-crystallization produced two distinct crystal forms, P2₁2₁2₁ (PDB ID: **26ZP**; 2.00 Å) and P6 (PDB ID: **27DO**; 2.50 Å). Both structures were refined with good agreement between the working and free-reflection sets, with **R_work_** / **R_free_** = 16.8/20.4% for **26ZP** and 19.9/24.4% for **27DO**, respectively [**Table 2**].

Both crystal forms retain the homodimeric architecture of KpnIMPase II , with Tyr-p bound within the catalytic cleft of both protomers [**Fig. 6A; Supplementary Fig. S6A**]. The Tyr-p molecules are well supported by the 2mFo–DFc electron-density maps, contoured at **0.70σ** and **0.75σ** for Chains A and B, respectively, (PDB: **26ZP**) and at **0.70σ** for both Tyr-p (PDB :**27DO**) [**Fig. 6B,6C]; [Supplementary Fig. S6B, S6C].** Thus, Tyr-p recognition is observed independently in two crystal forms and four crystallographic protomers.

**Fig. 6.**
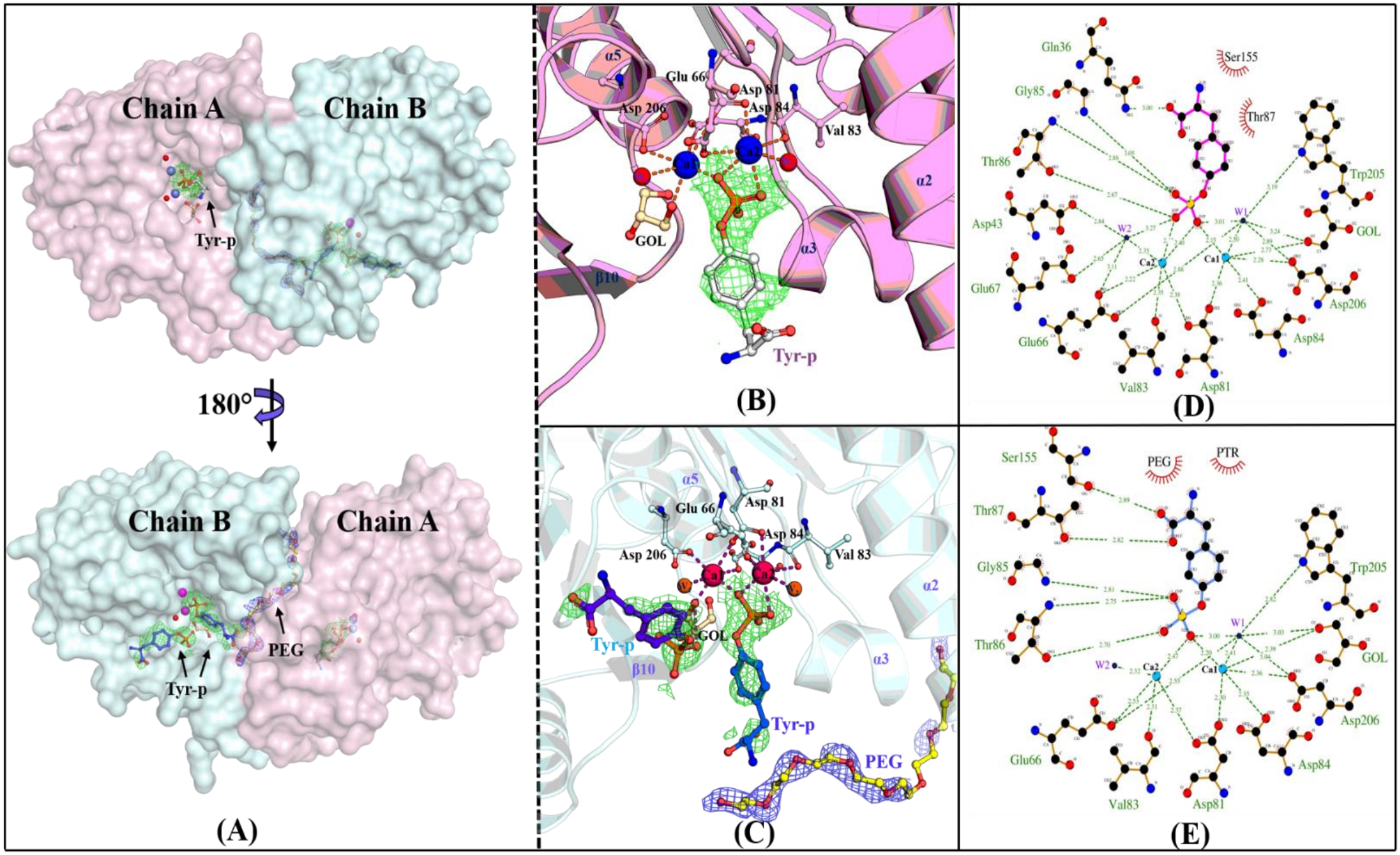
Structural basis of Tyr-p binding by KpnIMPase II. **(A)** Molecular surface representation of the dimeric Tyr-p bound KpnIMPase II crystal structure (PDB ID: 26ZP; 2.00 Å resolution), showing Chain A (light pink) and Chain B (pale cyan). Tyr-p molecules bound at the active sites of both chains are indicated. **(B, C)** Close-up views of the Tyr-p-binding pockets in Chains A and B, respectively, showing Tyr-p, active-site residues, Ca²⁺ ions, water molecules, and associated GOL and PEG molecules. The 2mFo−DFc electron-density map surrounding Tyr-p is displayed as a green mesh contoured at 0.70σ and 0.75σ for Chains A and B, respectively. The electron-density map surrounding the PEG molecule is displayed as a blue mesh contoured at 0.80σ for chain B.**(D, E)** Two-dimensional interaction diagrams of Tyr-p bound in Chains A and B, respectively, illustrating hydrogen-bonding and metal-mediated interactions with active-site residues, Ca²⁺ ions, and water molecules.

Strikingly, in both structures, the phosphotyrosine phosphate group occupies the conserved phosphate-binding region of the IMPase catalytic cleft. The phosphate is positioned within the acidic catalytic environment formed by the conserved **DPxDGT** motif (Asp81–Pro82–Val83– Asp84–Gly85–Thr86) together with Glu66, Glu67, and Asp206 [**Fig. 6B–6E; Supplementary Fig. S6B–S6E**]. Two Ca²⁺ ions and ordered water molecules surround the phosphate group at each active site, establishing a metal-associated interaction network with the ligand and catalytic residues [**Table 3**].

**Table 3.** Ca²⁺ coordination and ligand/water interactions in KpnIMPase II structures.

| **PDB ID** | **Ligand** | **Ca1 interactions** | **Ca2 interactions** |
|---|---|---|---|
| **44LX** | IPD | **Asp81** (O δ2) (1.8 Å);<br>**Asp84** (O δ1) (2.7 Å);<br>**Asp206** (O δ1) (2.2 Å);<br>**W1** (3.4 Å);<br>**IPD** phosphate **O9** (2.2 Å) | **Glu66** (O ε1) (2.9 Å);<br>**Asp81** (O δ1) (2.3 Å);<br>**Val83** (O α) (2.4 Å);<br>**W2** (2.4 Å);<br>**IPD** phosphate **O7** (2.3 Å) & **O9** (2.5 Å) |
| **26ZP** | pTyr | **Asp81** (O δ2) (2.6 Å);<br>**Asp84** (O δ1) (2.8 Å);<br>**Asp206** (O δ1) (2.4 Å);<br>**W1** (3.0 Å);<br>**GOL** (2.4 Å);<br>**PTR** phosphate **O1P** (1.9 Å) | **Glu66** (O ε1) (2.8 Å);<br>**Asp81** (O δ1) (2.4 Å);<br>**Val83** (O α) (2.7 Å);<br>**W2** (2.5 Å);<br>**PTR** phosphate **O1P** (2.4 Å) & **O3P** (2.4 Å) |
| **27DJ** | pNPP | **Asp81** (O δ2) (2.3 Å);<br>**Asp84** (O δ1) (2.4 Å);<br>**Asp206** (O δ1) (2.2 Å);<br>**W1** (2.3 Å); **W3** (2.8 Å);<br>**pNPP** phosphate **O4** (2.2 Å)/ GOL (3.5 Å )(B-Chain) | **Glu66** (O ε1) (2.8 Å);<br>**Asp81** (O δ1) (2.4 Å);<br>**Val83** (O α) (2.3 Å);<br>**W2** (2.3 Å);<br>**pNPP** phosphate **O4** (2.5 Å) (A-Chain)/ **W2** (2.35 Å)(B-Chain) |

The structural placement of Tyr-p closely parallels the phosphate-recognition mode observed in the IPD-bound structure (**44LX**). In both complexes, the phosphate group occupies the same conserved catalytic region, despite the substantially different chemical architectures of IPD and Tyr-p. Thus, the structure provides a direct structural connection between the canonical IMPase phosphate-binding machinery and the newly observed Tyr-p phosphatase activity of KpnIMPase II.

A further structural feature is observed specifically in Chain B of 26ZP, where an extended PEG molecule (PE8) occupies the region immediately adjacent to the Tyr-p-binding site [**Fig. 6C**]. The PEG molecule is supported by continuous 2mFo–DFc electron density, extending from the vicinity of the catalytic pocket toward the protein surface; the corresponding density is contoured at **0.80σ**. The trajectory of PE8 therefore traces an extended accessible path emerging from the Tyr-p-binding region, beyond the phosphate recognition centre.

Although PEG is a crystallization component, its extended trajectory from the Tyr-p-binding site toward the protein surface provides a structural clue for accommodating an extended phosphotyrosine containing substrate. Classical bacterial tyrosine kinases generate phosphorylated tyrosine-rich regions that are subsequently recognized and dephosphorylated by protein tyrosine phosphatases. The PEG trajectory observed adjacent to the bound Tyr-p suggests that a phosphotyrosine-containing peptide derived from such a tyrosine-rich region could retain its phosphotyrosine moiety within the conserved catalytic pocket while the peptide backbone extends along this accessible path. This provides a structural rationale for testing a tyrosine-rich phosphopeptide substrate as the next step toward establishing the physiological relevance of the Tyr-p phosphatase activity.

Together, the **26ZP** and **27DO** structures demonstrate reproducible Tyr-p recognition within the conserved IMPase catalytic architecture and reveal how the canonical phosphate-binding site can accommodate a phosphotyrosine substrate. The extended **PEG** trajectory observed in 26ZP further identifies an accessible region adjacent to the catalytic pocket that may accommodate larger phosphorylated substrates.

### 3.8 Structural basis of pNPP recognition by KpnIMPase II

Given the Zn²⁺-dependent phosphatase activity of KpnIMPase II toward both Tyr-p and pNPP [**Fig. 3; Fig. S5],** the crystal structure of KpnIMPase II in complex with p-nitrophenyl phosphate (pNPP) was determined at 2.28 Å resolution (PDB ID: **27DJ**). The structure crystallized in the P6 space group and contains a KpnIMPase II homodimer [**Fig. 7A**]. The structure was refined to **R_work_** / **R_free_** = 19.80/22.29%, with the complete crystallographic statistics summarized in [**Table 2**].

**Fig.7.**
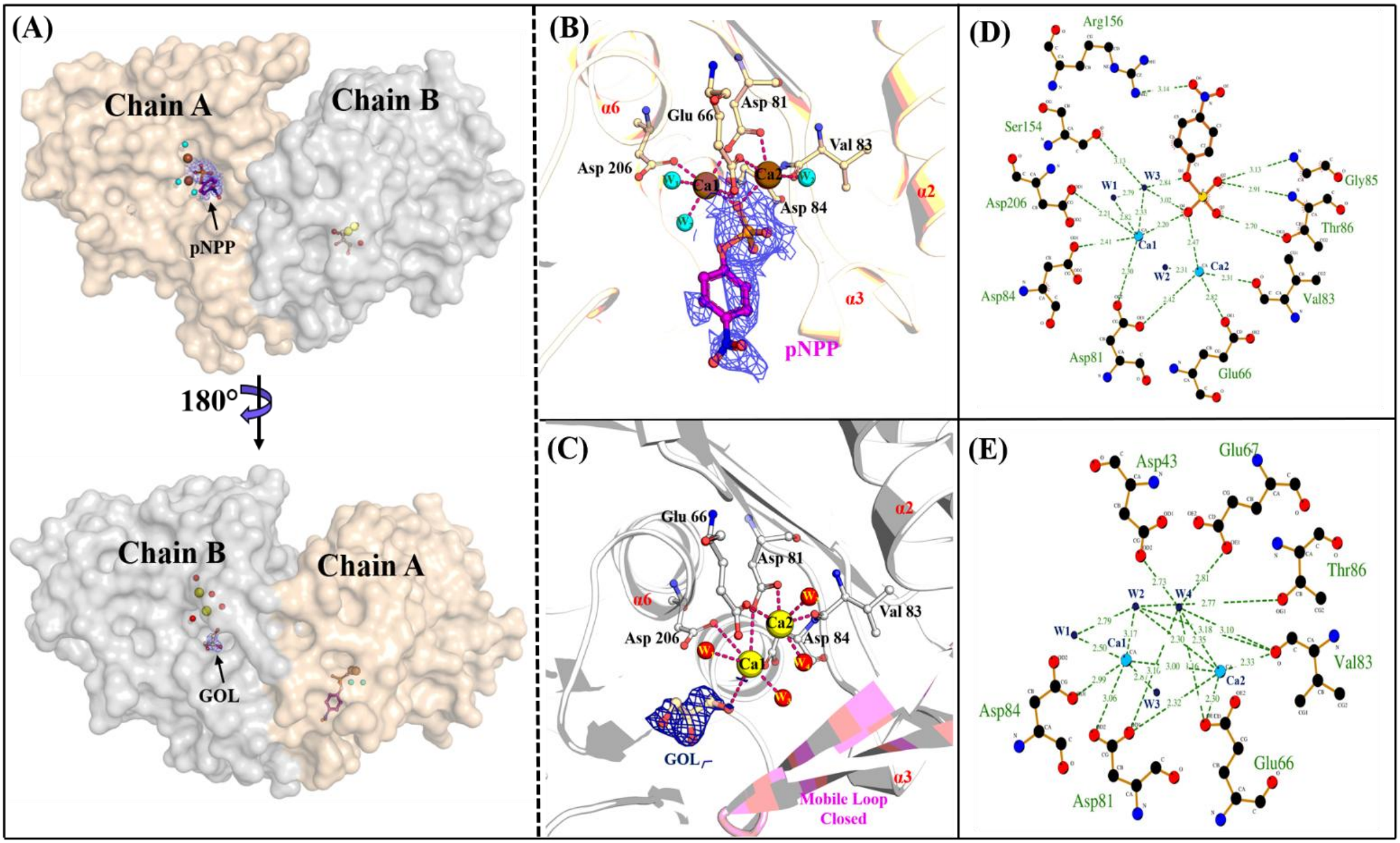
Structural basis of pNPP binding by KpnIMPase II. **(A)** Molecular surface representation of the dimeric KpnIMPase II structure containing pNPP and glycerol (GOL) (PDB ID: 27DJ; 2.28 Å resolution), with Chain A shown in wheat and Chain B in grey. The pNPP molecule bound at the active site of Chain A and GOL bound in Chain B are indicated. **(B, C)** Close-up views of the ligand-binding sites in Chain A and Chain B, respectively. pNPP bound at the active site of Chain A, showing the ligand, active-site residues, Ca²⁺ ions, water molecules, and associated interactions. The **2mFo−DFc electron-density map** surrounding pNPP is shown as a blue mesh contoured at **0.75σ**. GOL bound in Chain B, showing the active-site residues, Ca²⁺ ions, water molecules, and interactions with the ligand. The electron-density map surrounding GOL is shown as a blue mesh contoured at **1.0σ**. **(D)** pNPP-binding interactions in Chain A, showing hydrogen-bonding and metal-mediated interactions involving pNPP, active-site residues, Ca²⁺ ions, and water molecules. **(E)** Ca²⁺ coordination and water-mediated interactions in Chain B in the **absence of a bound ligand**, with the mobile loop adopting a closed conformation.

In Chain A, pNPP is clearly resolved within the catalytic cleft, supported by the 2mFo–DFc electron-density map contoured at **0.75σ** [**Fig. 7B**]. The phosphate group occupies the conserved dinuclear metal-binding centre, positioned between the two Ca²⁺ ions and the surrounding catalytic residues, whereas the p-nitrophenyl group extends toward the entrance of the active-site cleft [**Fig. 7B,7D**]. Ordered water molecules are also retained around the metal-associated catalytic centre.

The pNPP-bound active site preserves the conserved catalytic architecture observed in the IPD- and Tyr-p-bound structures, including the **DPxDGT** motif and the two metal-binding sites. Superposition of Chain A from **27DJ**, **44LX** (IPD), and **26ZP** (Tyr-p) shows that the phosphate groups of all three ligands occupy the same catalytic phosphate-binding region, with the corresponding catalytic residues, Ca²⁺ ions, and ordered water molecules retaining similar spatial arrangements **[Supplementary Fig. S7A].** Despite the distinct chemical structures of IPD, Tyr-p, and pNPP, their phosphate groups therefore converge on the same metal-associated catalytic centre.

In contrast, Chain B of 27DJ lacks bound pNPP and contains glycerol (GOL) near the active site [**Fig. 7C, 7E].** The mobile loop adopts a closed conformation in this protomer, while the two Ca²⁺ ions and associated water molecules remain positioned within the catalytic centre. Glycerol occupies the region adjacent to the Ca1 site. Superposition of Chain B from 27DJ with the IPD-bound 44LX and Tyr-p-bound 26ZP structures shows that the latter two protomers accommodate their respective phosphate-containing ligands with an accessible active site, whereas the pNPP-free Chain B of 27DJ displays the closed mobile loop and the glycerol occupies a position corresponding to the inositol moiety of IPD [**Supplementary Fig. S7B**]. The open, pNPP-bound Chain A and the closed, pNPP-free Chain B further indicate that the mobile loop contributes to controlling access to the conserved catalytic centre.

Together, the 27DJ structure and the comparative analysis demonstrate that pNPP is recognized through the same conserved phosphate-binding architecture used by IPD and Tyr-p, while the two protomers capture distinct mobile-loop conformations associated with ligand-bound and ligand-free active sites.

## 4. Discussion

The present study provides the structural and biochemical characterisation of KpnIMPase II from *Klebsiella pneumoniae*. KpnIMPase II maintains the conserved catalytic architecture of the IMPase family, while exhibiting an expanded substrate profile under Zn²⁺-dependent conditions. Most notably, Zn²⁺ supports hydrolysis of IPD, Tyr-p and pNPP, and the crystal structures of KpnIMPase II in complex with IPD, Tyr-p and pNPP show that these chemically distinct phosphomonoesters are accommodated within the same conserved phosphate-binding region. These findings indicate that the conserved IMPase catalytic framework can support metal-dependent variation in substrate utilisation.

KpnIMPase II retains the principal sequence and structural features of the IMPase family despite moderate sequence identity with characterised homologs. The conserved **DPxDGT** motif and residues associated with metal coordination are maintained, while sequence variation is more evident outside the active-site region. The crystal structure further shows that KpnIMPase II adopts the characteristic IMPase/SuhB fold, with **Glu66, Asp81, Asp84, Thr86, Glu199 and Asp206** occupying conserved positions within the catalytic cleft. Similar conservation of the catalytic architecture has been reported across bacterial and eukaryotic IMPases **^[1,2,38]^**. The mobile loop adjacent to the catalytic cleft is also a conserved structural feature of this enzyme family and has been implicated in substrate access and catalytic organisation **^[6]^**. The three IMPase-like proteins of *K. pneumoniae* retain the conserved active-site region but differ in regions corresponding to the AR2-interaction surface of SuhB. SuhB has been shown to interact with the NusA AR2 domain through a surface distinct from its catalytic centre **^[39]^**. Thus, KpnIMPase II retains the conserved catalytic framework while showing sequence divergence outside the core active site.

The biochemical properties of KpnIMPase II are consistent with those reported for IMPase-family enzymes. The enzyme preferentially hydrolyses IPD and exhibits Mg²⁺-dependent activity with inhibition by Li⁺. Mg²⁺ dependence and Li⁺ sensitivity are characteristic properties of IMPases, and structural studies have established metal-dependent catalysis within the conserved IMPase active site **^[1,2,15].^** The observed dimeric state is consistent with the oligomeric organization reported for several IMPase homologs **^[1,40]^**. Besides Mg²⁺, Co²⁺, Mn²⁺ and Zn²⁺ also supported IPD hydrolysis when tested individually. In contrast, several metal ions inhibited Mg²⁺-dependent IPD hydrolysis when tested at equimolar concentrations, indicating competition with Mg²⁺. These findings are consistent with the metal-dependent catalytic properties of IMPases **^[2,15]^.**

Interestingly, Zn²⁺-dependent phosphatase activity has previously been reported for mammalian IMPase. A Zn²⁺-dependent acid phosphatase purified from bovine brain was identified as myo-inositol-1-phosphatase and was shown to hydrolyse pNPP and L-phosphotyrosine in the presence of Zn²⁺ **^[16,41]^**. Consistent with this observation, KpnIMPase II hydrolyses IPD, Tyr-p and pNPP under Zn²⁺-supported conditions. IPD and Tyr-p also display different responses to Zn²⁺, including distinct activation constants and Hill coefficients, indicating that the Zn²⁺-dependent response varies with the substrate. The reduced sensitivity to Li⁺ under Zn²⁺-supported conditions further distinguishes this activity from the Mg²⁺-dependent reaction. Thus, Zn²⁺ does not simply substitute for Mg²⁺ in the canonical IMPase reaction but is associated with an expanded phosphatase substrate profile.

The crystal structures provide a structural basis for this expanded substrate profile. In the IPD-bound structure (PDB: **44LX**), the phosphate group is positioned between two Ca²⁺ ions and surrounded by the conserved acidic residues and ordered water molecules. A similar arrangement is observed in the Tyr-p bound structures (PDB: **26ZP,27DO**), where the phosphate group occupies the conserved IMPase phosphate-binding region. Tyr-p was observed independently in two crystal forms and in each crystallographic protomers, indicating that its placement within the catalytic cleft is reproducible. The pNPP-bound structure (PDB:**27DJ**) shows the same phosphate-binding arrangement, with the phosphate group positioned within the dinuclear metal-associated centre while the p-nitrophenyl group extends towards the entrance of the catalytic cleft. Superposition of the IPD, Tyr-p and pNPP-bound structures therefore shows convergence of the three phosphate groups at the same catalytic region.

This structural convergence is consistent with previous structural studies showing that IMPase-family enzymes can accommodate chemically different phosphate-containing substrates within a conserved catalytic framework. In particular, the Staphylococcal dual-specific IMPase/NADP(H) phosphatase was shown to accommodate NADP(H) within an expanded active-site cleft, with structural differences surrounding the conserved catalytic region contributing to substrate promiscuity **^[13,14]^**. Thus, in KpnIMPase II, the conserved phosphate-recognition machinery appears to provide the principal anchor for substrate binding, whereas the non-phosphate portions of IPD, Tyr-p and pNPP extend into the surrounding cleft. The present structures therefore provide a structural explanation for the expanded substrate profile without requiring a second catalytic site.

The mobile loop provides an additional structural element relevant to substrate access. The IPD-bound structure contains an open mobile loop in both protomers, whereas the pNPP structure captures an open conformation in the ligand-bound Chain A and a closed conformation in the pNPP-free Chain B. Similar ligand-associated mobile-loop rearrangements have been described in IMPase/FBPase-family enzymes and have been linked to access and organisation of the catalytic centre **^[6]^**. The present structures therefore support a role for the mobile loop in controlling access to the conserved catalytic region, although the available structures do not establish whether loop closure is directly coupled to catalysis.

The pNPP results provide an additional biochemical and structural indication of the expanded phosphatase activity. pNPP shows Zn²⁺-dependent hydrolysis, and its phosphate group occupies the same conserved catalytic region used by IPD and Tyr-p. This observation is consistent with the ability of the Zn²⁺-supported catalytic state to accommodate chemically distinct phosphomonoesters. However, pNPP is an artificial substrate and therefore does not establish a physiological substrate for KpnIMPase II.

The Zn²⁺-dependent Tyr-p activity is also notable. KpnIMPase II is best described as exhibiting **tyrosine phosphatase-like activity**, rather than as a classical protein tyrosine phosphatase. Classical protein tyrosine phosphatases contain the conserved C(X)₅R motif, including the catalytic cysteine required for phosphotyrosine hydrolysis **^[42]^**. KpnIMPase II instead retains the metal-dependent IMPase catalytic architecture and lacks this characteristic PTP motif. Moreover, the present study demonstrates hydrolysis of free L-tyrosine phosphate (Tyr-p), rather than phosphotyrosine-containing peptides or proteins. Thus, KpnIMPase II exhibits Zn²⁺-dependent tyrosine phosphatase-like activity, although its activity toward protein or peptide substrates remains to be established.

The PEG molecule observed adjacent to Tyr-p in Chain B (PDB: **26ZP**) structure provides an additional structural observation. PEG extends from the vicinity of the Tyr-p binding site towards the protein surface, indicating accessible space adjacent to the phosphate-recognition region. However, PEG is a crystallization component and does not establish phosphopeptide binding. This observation therefore provides a structural basis for testing whether phosphotyrosine-containing peptides can be accommodated at this site.

The potential biological relevance of this activity in *K. pneumoniae* remains to be established. Bacterial tyrosine phosphorylation is associated with diverse cellular processes, including regulation of polysaccharide biosynthesis, and Wzc/Wzb systems provide a well-established example of reversible tyrosine phosphorylation associated with capsule production **^[43,44]^**. However, the present study does not demonstrate an interaction of KpnIMPase II with Wzc, Wzb or any cellular phosphoprotein. Therefore, whether KpnIMPase II contributes to a tyrosine-phosphorylation pathway in *K. pneumoniae* cannot presently be concluded. Demonstrating activity towards phosphotyrosine-containing peptides or cellular phosphoproteins will be required to establish the physiological relevance of the observed Tyr-p activity.

In conclusion, KpnIMPase II retains the conserved structural and catalytic framework of the IMPase family while exhibiting an expanded phosphatase substrate profile under Zn²⁺-dependent conditions. The biochemical analyses demonstrate Zn²⁺-dependent hydrolysis of IPD, Tyr-p and pNPP, whereas the corresponding crystal structures show that these substrates converge on the same conserved phosphate-binding centre. Together, these observations support metal-dependent catalytic plasticity in KpnIMPase II, with Zn²⁺-dependent Tyr-p hydrolysis representing a tyrosine phosphatase-like activity within a bacterial IMPase-family enzyme. Whether this activity extends to phosphotyrosine-containing peptides or proteins remains to be determined.

## SUPPLEMENTARY FIGURES

**Fig. S1.**
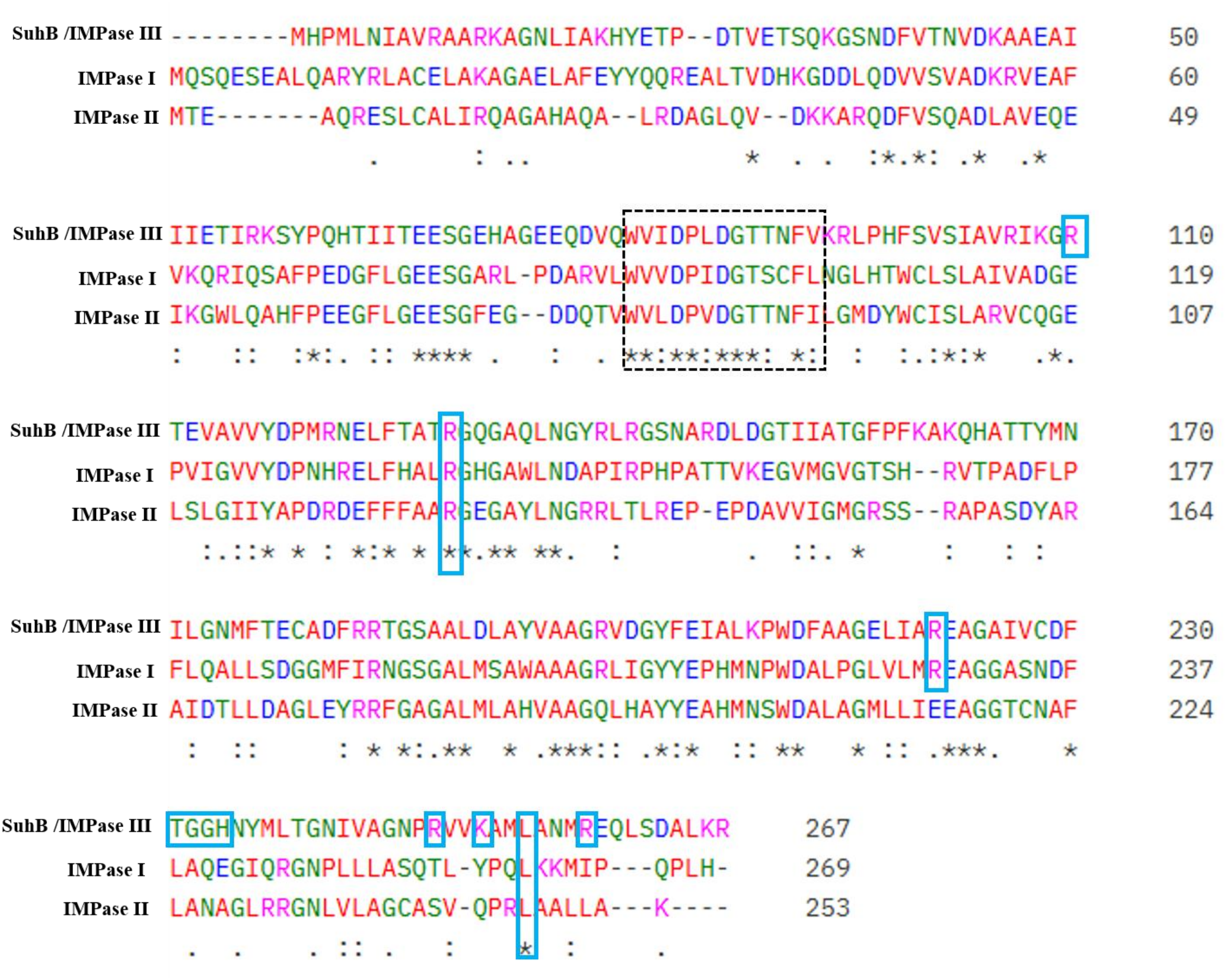
Amino acid sequence alignment of IMPases from *Klebsiella pneumoniae*. The **black box** highlights the conserved active-site region involved in metal binding and catalysis, whereas the **blue boxes** indicate residues corresponding to the **AR2-interaction region of SuhB**, highlighting sequence differences among the *K. pneumoniae* IMPases.

**Fig. S2.**
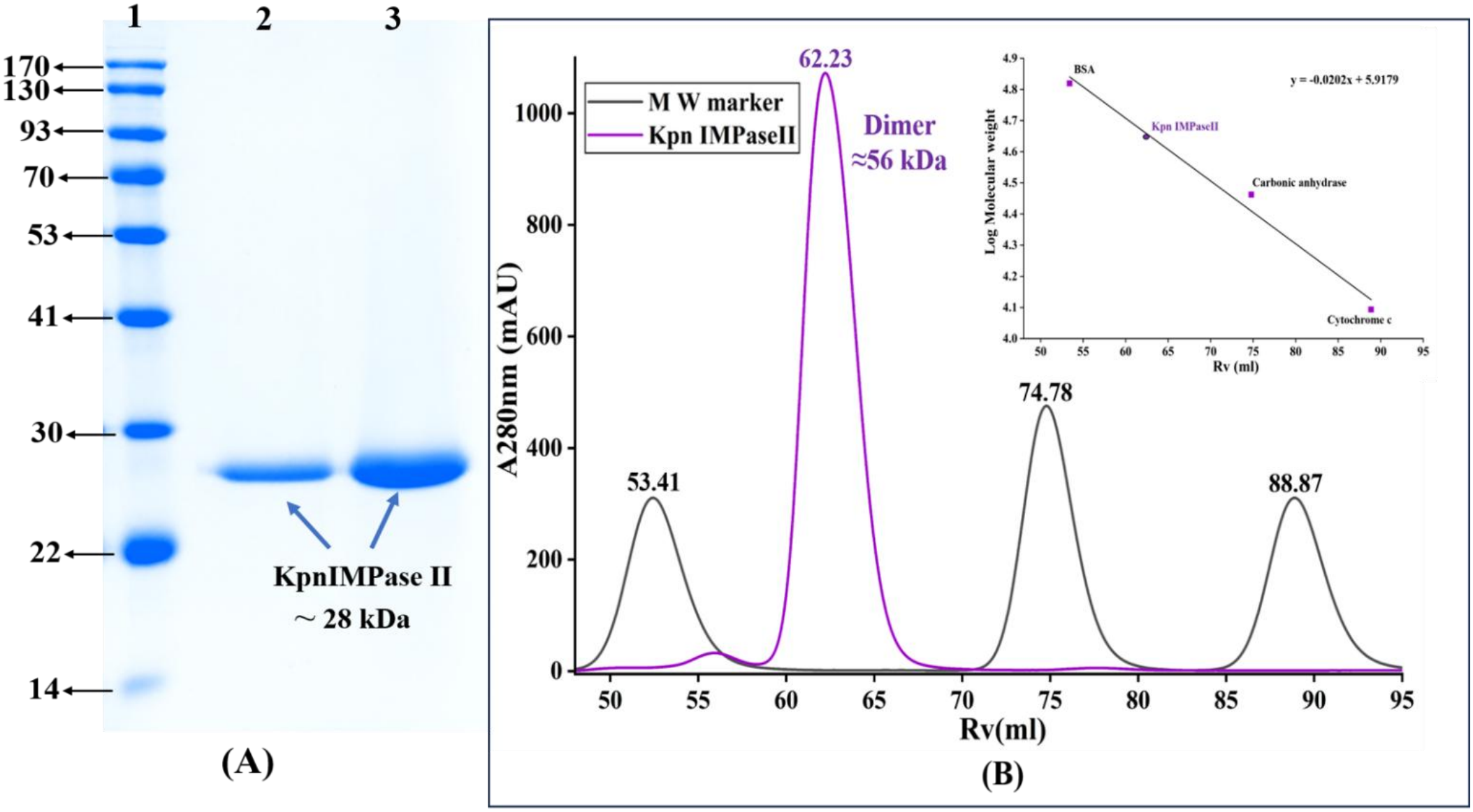
Purification and oligomeric characterization of KpnIMPase II: **(A)** SDS–PAGE (12%) analysis of KpnIMPase II purification, lane 1 - molecular-weight marker (kDa); lane 2 - KpnIMPase II after Ni–NTA immobilized metal affinity chromatography (IMAC); lane 3 - pooled KpnIMPase II fraction obtained after size-exclusion chromatography (SEC). KpnIMPase II migrated at an apparent molecular mass of approximately **28 kDa**. **(B)** SEC profile of KpnIMPase II following Ni–NTA IMAC purification. KpnIMPase II eluted at **62.23 mL**, corresponding to an apparent molecular mass of approximately **56 kDa** based on the SEC calibration curve (inset), consistent with a **dimeric state in solution**. The inset shows the calibration curve generated using the indicated molecular-weight standards.

**Figure S3.**
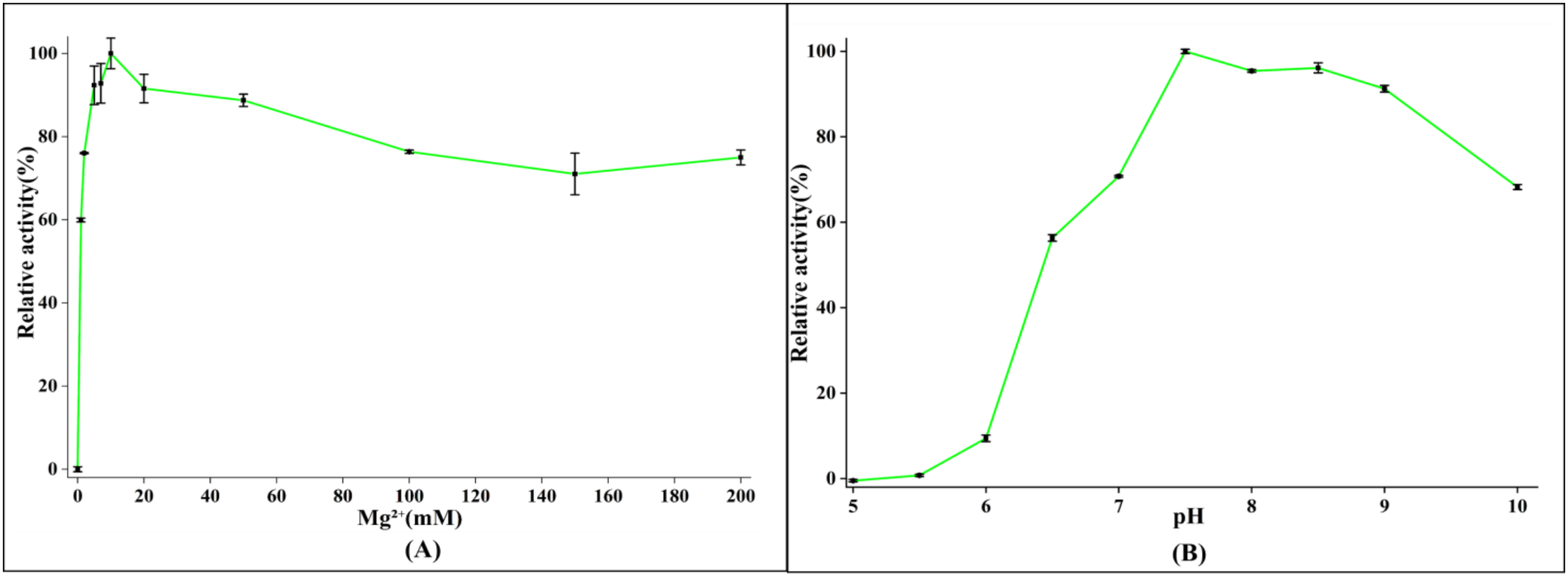
Mg²⁺-dependent IPD hydrolysis by KpnIMPase II. **(A)** Mg²⁺ concentration dependence of IPD hydrolysis. **(B)** pH dependence of Mg²⁺-dependent IPD hydrolysis, with maximum activity observed at approximately pH 7.5. Relative activity is expressed as a percentage of the maximum activity.

**Fig. S4.**
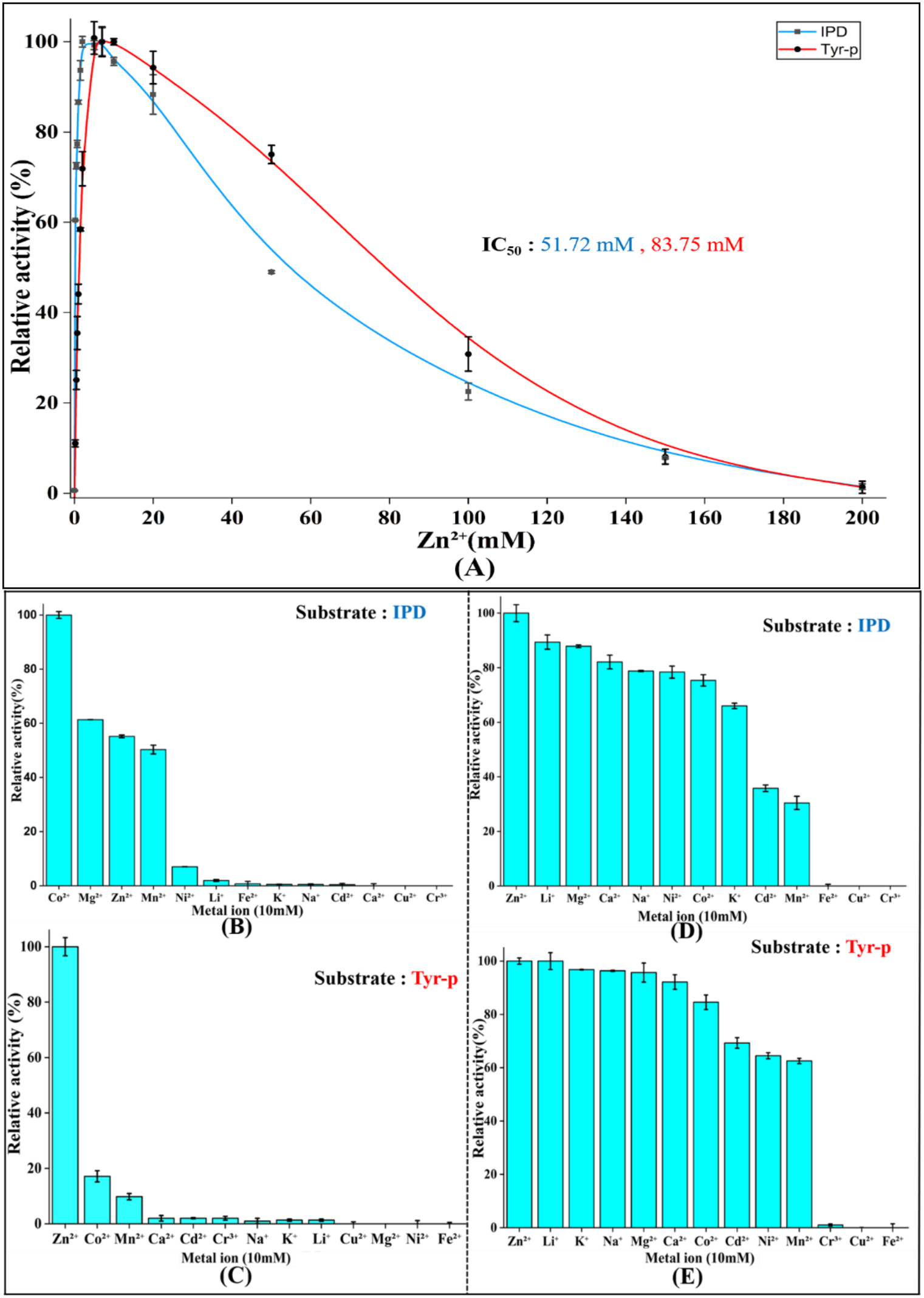
Effect of Zn²⁺ and other metal ions on KpnIMPase II activity. **(A)** Inhibition of IPD and Tyr-p hydrolysis at high Zn²⁺ concentrations. IC₅₀ values were 51.72 mM and 83.75 mM for IPD and Tyr-p, respectively. **(B)** Activation of KpnIMPase II-mediated IPD hydrolysis by different metal ions. **(C)** Activation of KpnIMPase II-mediated Tyr-p hydrolysis by different metal ions. **(D)** Inhibition of Zn²⁺-dependent IPD hydrolysis by different metal ions. **(E)** Inhibition of Zn²⁺-dependent Tyr-p hydrolysis by different metal ions. All experiments were performed at pH 6.5, and data are presented as mean ± SD (n = 3).

**Fig. S5.**
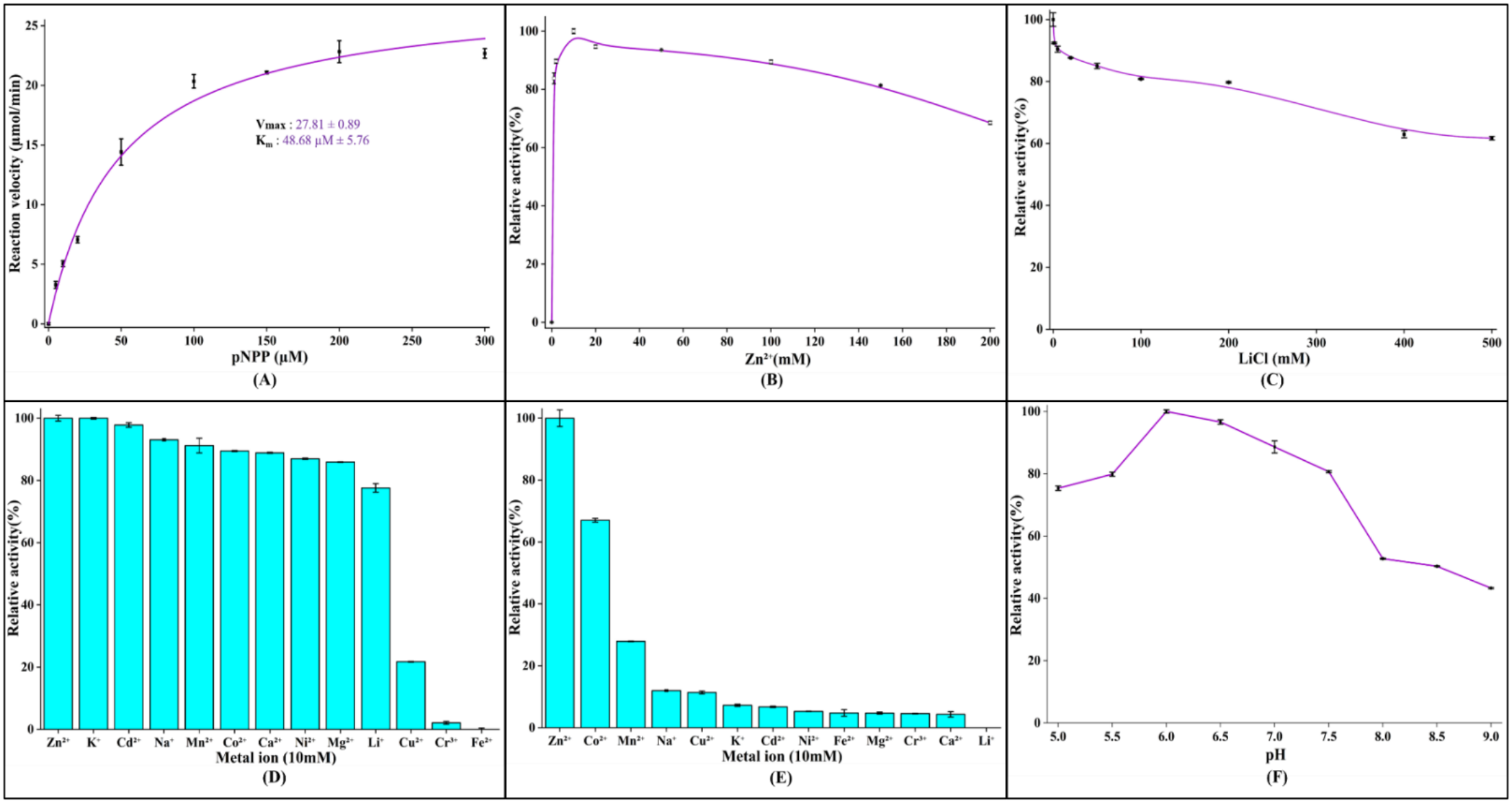
Zn²⁺-dependent catalytic characterization of pNPP hydrolysis by KpnIMPase II. (A) Steady-state kinetics of pNPP hydrolysis under optimized Zn²⁺ conditions. The data were fitted to the Michaelis–Menten equation. (B) Effect of Zn²⁺ concentration on pNPP hydrolysis. (C) Effect of LiCl concentration on Zn²⁺-dependent pNPP hydrolysis. (D) Substitution of Zn²⁺ by different metal ions in pNPP hydrolysis. (E) Activation of pNPP hydrolysis by different metal ions, with Zn²⁺ as the reference. (F) Effect of pH on pNPP hydrolysis. Relative activity is expressed as a percentage of the maximum activity. Assays in panels A–E were performed at pH 6.5. Data are presented as mean ± SD (n = 3).

**Fig. S6.**
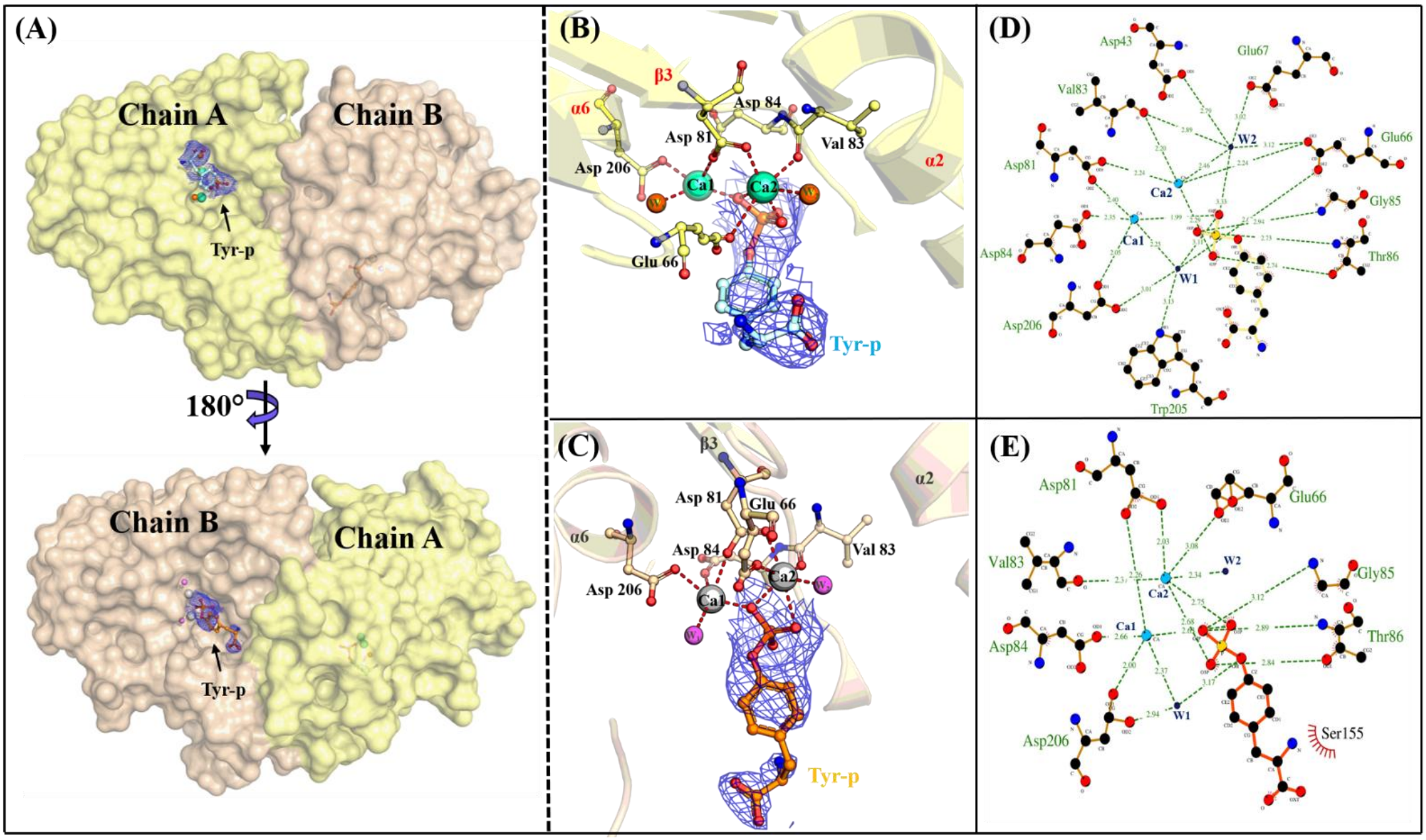
Structural basis of Tyr-p binding by KpnIMPase II. **(A)** Molecular surface representation of the dimeric Tyr-p bound KpnIMPase II crystal structure (PDB ID: 27DO; 2.50 Å resolution), showing Chain A (Pale yellow) and Chain B (Wheat). Tyr-p molecules bound at the active sites of both chains are indicated. **(B, C)** Close-up views of the Tyr-p-binding pockets in Chains A and B, respectively, showing Tyr-p, active-site residues, Ca²⁺ ions, and water molecules. The 2mFo−DFc electron-density map surrounding Tyr-p is displayed as a blue mesh contoured at 0.75σ Chains A and B, respectively.**(D, E)** Two-dimensional interaction diagrams of Tyr-p bound in Chains A and B, respectively, illustrating hydrogen- bonding and metal-mediated interactions with active-site residues, Ca²⁺ ions, and water molecules.

**Fig. S7:**
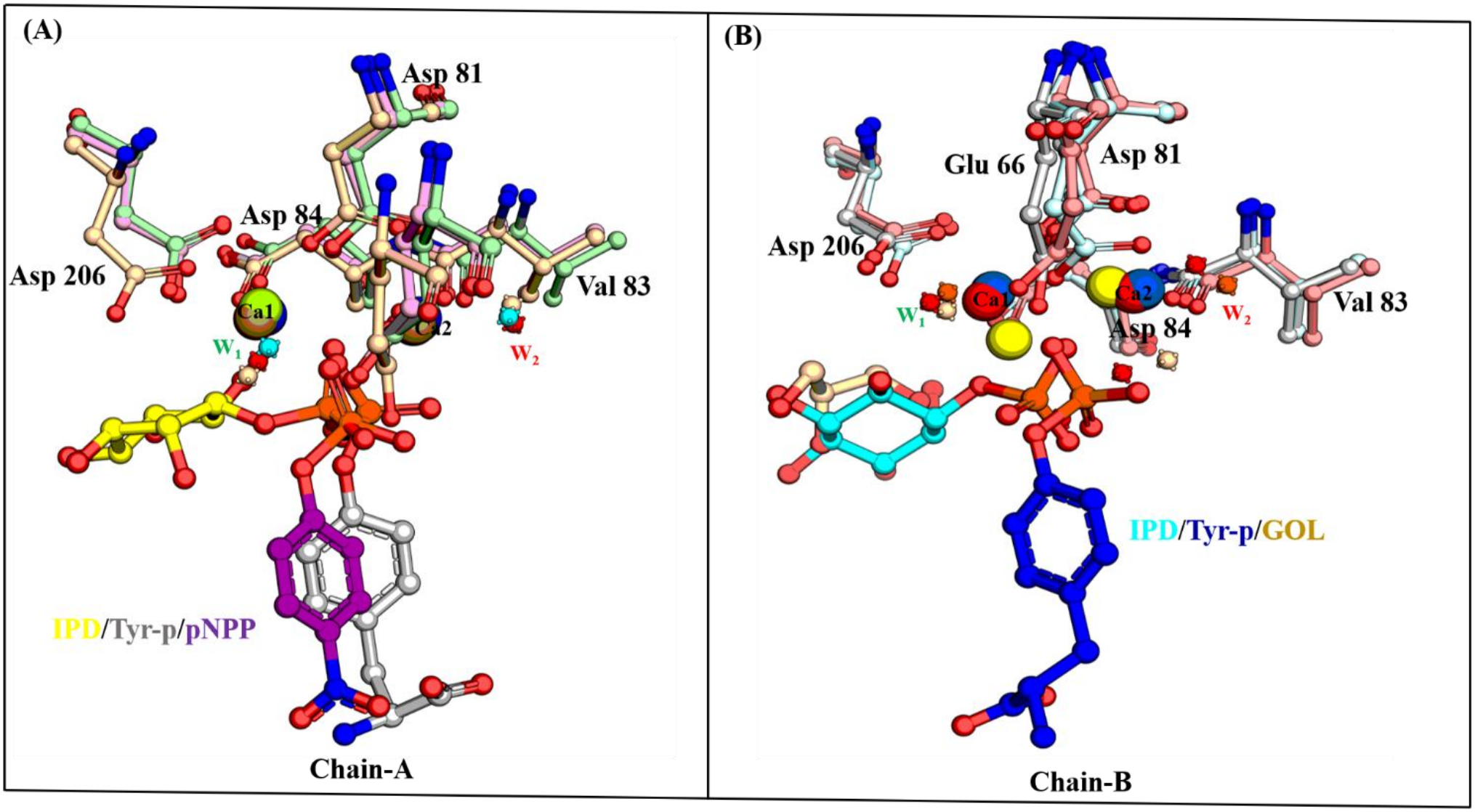
**(A)** Superposition of Chain A of KpnIMPase II crystal structures in complex with IPD, Tyr-p, and pNPP. The **IPD bound structure (PDB ID: 44LX; 2.76 Å)** is shown in **pale green**, the **Tyr-p bound structure (PDB ID: 26ZP; 2.00 Å)** in **light pink**, and the **pNPP bound structure (PDB ID: 27DJ; 2.28 Å)** in **wheat**. IPD, Tyr-p, and pNPP are shown in **yellow, grey80, and purple**, respectively. The two Ca²⁺ ions associated with the structures are shown in **lime (44LX), blue (26ZP), and brown (27DJ)**, while the corresponding ordered water molecules are shown in **wheat (44LX), red (26ZP), and cyan (27DJ)**. Conserved active-site residues involved in ligand binding and metal coordination are shown to illustrate the preservation of the catalytic architecture across the three ligand-bound structures. **(B)** Superposition of Chain B of KpnIMPase II crystal structures in complex with IPD, Tyr-p, and glycerol. The **IPD-bound structure (PDB ID: 44LX; 2.76 Å)** is shown in **salmon**, the **Tyr-p bound structure (PDB ID: 26ZP; 2.00 Å)** in **pale cyan**, and the **pNPP unbound structure (PDB ID: 27DJ; 2.28 Å)** in **grey80**. IPD, Tyr-p, and glycerol are shown in **cyan, blue, and wheat**, respectively. **In Chain B of 27DJ, glycerol is observed instead of pNPP, consistent with the closed conformation of the mobile loop that prevents pNPP binding.** The two Ca²⁺ ions associated with the structures are shown in **sky blue (44LX), red (26ZP), and yellow (27DJ)**, while the corresponding ordered water molecules are shown in **deep teal (44LX), orange (26ZP), and red (27DJ)**. Conserved active-site residues involved in ligand binding and metal coordination are shown to illustrate the preservation of the catalytic architecture across the three structures.

## References

1. Bone R, Springer JP, Atack JR. Structure of inositol monophosphatase, the putative target of lithium therapy. Proc Natl Acad Sci U S A. 1992;89(21):10031–10035. doi:10.1073/pnas.89.21.10031.

2. Bone R, Frank L, Springer JP, Atack JR. Structural studies of metal binding by inositol monophosphatase: evidence for two-metal ion catalysis. Biochemistry. 1994; 33:9468– 9476. doi:10.1021/bi00198a012.

3. Patel S, Martínez-Ripoll M, Blundell TL, Albert A. Structural enzymology of Li⁺-sensitive/Mg²⁺-dependent phosphatases. J Mol Biol. 2002; 320:1087–1094. doi:10.1016/S0022-2836(02)00564-8.

4. Stec B, Yang H, Johnson KA, Chen L, Roberts MF. MJ0109 is an enzyme that is both an inositol monophosphatase and the ’missing’ archaeal fructose-1,6-bisphosphatase. Nat Struct Biol. 2000; 7:1046–1050. doi:10.1038/80968.

5. Johnson KA, Chen L, Yang H, Roberts MF, Stec B. Crystal structure and catalytic mechanism of the MJ0109 gene product: a bifunctional enzyme with inositol monophosphatase and fructose 1,6-bisphosphatase activities. Biochemistry. 2001; 40:618–630. doi:10.1021/bi0016422.

6. Stieglitz KA, Johnson KA, Yang H, Roberts MF, Seaton BA, Head JF, Stec B. Crystal structure of a dual activity IMPase/FBPase (AF2372) from *Archaeoglobus fulgidus*. The story of a mobile loop. J Biol Chem. 2002; 277:22863–22874. doi:10.1074/jbc.M201042200.

7. Fukuda C, Kawai S, Murata K. NADP(H) phosphatase activities of archaeal inositol monophosphatase and eubacterial 3′-phosphoadenosine 5′-phosphate phosphatase. Appl Environ Microbiol. 2007; 73:5447–5452. doi:10.1128/AEM.02703-06.

8. Li Z, Stieglitz KA, Shrout AL, Wei Y, Weis RM, Stec B, Roberts MF. Mobile loop mutations in an archaeal inositol monophosphatase: modulating three-metal ion assisted catalysis and lithium inhibition. Protein Sci. 2010; 19:309–318. doi:10.1002/pro.315.

9. Nigou J, Dover LG, Besra GS. Purification and biochemical characterization of *Mycobacterium tuberculosis* SuhB, an inositol monophosphatase involved in inositol biosynthesis. Biochemistry. 2002; 41:4392–4398. doi:10.1021/bi0160056.

10. Chen L, Roberts MF. Overexpression, purification, and analysis of complementation behavior of *E. coli* SuhB protein: comparison with bacterial and archaeal inositol monophosphatases. Biochemistry. 2000; 39:4145–4153. doi:10.1021/bi992424f.

11. Li K, Xu C, Jin Y, Sun Z, Liu C, Shi J, Chen G, Chen R, Jin S, Wu W. SuhB is a regulator of multiple virulence genes and essential for pathogenesis of *Pseudomonas aeruginosa*. mBio. 2013;4:e00419–13. doi:10.1128/mBio.00419-13.

12. Li K, Yang G, Debru AB, Li P, Zong L, Li P, Xu T, Wu W, Jin S, Bao Q. SuhB regulates the motile-sessile switch in *Pseudomonas aeruginosa* through the Gac/Rsm pathway and c-di-GMP signaling. Front Microbiol. 2017; 8:1045. doi:10.3389/fmicb.2017.01045.

13. Bhattacharyya S, Dutta D, Saha B, Ghosh AK, Das AK. Crystal structure of Staphylococcal dual specific inositol monophosphatase/NADP(H) phosphatase (SAS2203) delineates the molecular basis of substrate specificity. Biochimie. 2012; 94:879–890. doi: 10.1016/j.biochi.2011.12.007.

14. Bhattacharyya S, Dutta A, Dutta D, Ghosh AK, Das AK. Structural elucidation of the NADP(H) phosphatase activity of staphylococcal dual-specific IMPase/NADP(H) phosphatase. Acta Crystallogr D Struct Biol. 2016; 72:281–290. doi:10.1107/S2059798316000620.

15. Dutta A, Bhattacharyya S, Dutta D, Das AK. Structural elucidation of the binding site and mode of inhibition of Li⁺ and Mg²⁺ in inositol monophosphatase. FEBS J. 2014; 281:5309–5324. doi:10.1111/febs.13070.

16. Caselli A, Cirri P, Bonifacio S, Manao G, Camici G, Cappugi G, Moneti G, Ramponi G. Identity of zinc ion-dependent acid phosphatase from bovine brain and myo-inositol 1-phosphatase. Biochim Biophys Acta. 1996; 1290:241–249. doi:10.1016/0304-4165(96)00022-0.

17. Grangeasse C, Cozzone AJ, Deutscher J, Mijakovic I. Tyrosine phosphorylation: an emerging regulatory device of bacterial physiology. Trends Biochem Sci. 2007; 32:86–94. doi: 10.1016/j.tibs.2006.12.004.

18. Vincent C, Doublet P, Grangeasse C, Vaganay E, Cozzone AJ, Duclos B. Cells of *Escherichia coli* contain a protein-tyrosine kinase, Wzc, and a phosphotyrosine-protein phosphatase, Wzb. J Bacteriol. 1999; 181:3472–3477. doi:10.1128/JB.181.11.3472-3477.1999.

19. Lin MH, Hsu TL, Lin SY, Pan YJ, Jan JT, Wang JT, Khoo KH, Wu SH. Phosphoproteomics of *Klebsiella pneumoniae* NTUH-K2044 reveals a tight link between tyrosine phosphorylation and virulence. Mol Cell Proteomics. 2009; 8:2613– 2623. doi:10.1074/mcp.M900276-MCP200.

20. Russo TA, Marr CM. Hypervirulent *Klebsiella pneumoniae*. Clin Microbiol Rev. 2019;32: e00001–19. doi:10.1128/CMR.00001-19.

21. Martin RM, Bachman MA. Colonization, infection, and the accessory genome of *Klebsiella pneumoniae*. Front Cell Infect Microbiol. 2018; 8:4. doi:10.3389/fcimb.2018.00004.

22. Wyres KL, Lam MMC, Holt KE. Population genomics of *Klebsiella pneumoniae*. Nat Rev Microbiol. 2020; 18:344–359. doi:10.1038/s41579-019-0315-1.

23. UniProt Consortium. UniProt: the Universal Protein Knowledgebase in 2023. Nucleic Acids Res. 2023;51(D1):D523–D531. doi:10.1093/nar/gkac1052.

24. Berman HM, Westbrook J, Feng Z, et al. The Protein Data Bank. Nucleic Acids Res. 2000;28(1):235–242. doi:10.1093/nar/28.1.235.

25. Thompson JD, Higgins DG, Gibson TJ. CLUSTAL W: improving the sensitivity of progressive multiple sequence alignment through sequence weighting, position-specific gap penalties and weight matrix choice. Nucleic Acids Res. 1994;22(22):4673–4680. doi:10.1093/nar/22.22.4673.

26. Robert X, Guillon C, Gouet P. FoldScript: a web server for the efficient analysis of AI-generated 3D protein models. Nucleic Acids Res. 2025;53(W1):W277–W282. doi:10.1093/nar/gkaf326.

27. Kumar A, Ghosh B, Poswal HK, et al. Protein crystallography beamline (PX-BL21) at Indus-2 synchrotron. J Synchrotron Radiat. 2016;23(2):629–634. doi:10.1107/S160057751600076X.

28. Kabsch W. XDS. Acta Crystallogr D Biol Crystallogr. 2010;66(Pt 2):125–132. doi:10.1107/S0907444909047337.

29. Evans PR. An introduction to data reduction: space-group determination, scaling and intensity statistics. Acta Crystallogr D Biol Crystallogr. 2011;67(Pt 4):282–292. doi:10.1107/S090744491003982X.

30. Potterton E, Briggs P, Turkenburg M, Dodson E. A graphical user interface to the CCP4 program suite. Acta Crystallogr D Biol Crystallogr. 2003;59(Pt 7):1131–1137. doi:10.1107/s0907444903008126.

31. Kantardjieff KA, Rupp B. Matthews coefficient probabilities: Improved estimates for unit cell contents of proteins, DNA, and protein-nucleic acid complex crystals. Protein Sci. 2003;12(9):1865–1871. doi:10.1110/ps.0350503.

32. McCoy AJ, Grosse-Kunstleve RW, Adams PD, Winn MD, Storoni LC, Read RJ. Phaser crystallographic software. J Appl Crystallogr. 2007;40(Pt 4):658–674. doi:10.1107/S0021889807021206.

33. Murshudov GN, Skubák P, Lebedev AA, et al. REFMAC5 for the refinement of macromolecular crystal structures. Acta Crystallogr D Biol Crystallogr. 2011;67(Pt 4):355–367. doi:10.1107/S0907444911001314.

34. Liebschner D, Afonine PV, Baker ML, et al. Macromolecular structure determination using X-rays, neutrons and electrons: recent developments in Phenix. Acta Crystallogr D Struct Biol. 2019;75(Pt 10):861–877. doi:10.1107/S2059798319011471.

35. Emsley P, Lohkamp B, Scott WG, Cowtan K. Features and development of Coot. Acta Crystallogr D Biol Crystallogr. 2010;66(Pt 4):486–501. doi:10.1107/S0907444910007493.

36. Jumper J, Evans R, Pritzel A, et al. Highly accurate protein structure prediction with AlphaFold. Nature. 2021;596(7873):583–589. doi:10.1038/s41586-021-03819-2

37. Schrödinger, LLC. *The PyMOL Molecular Graphics System*. Version 3.2. Schrödinger, LLC; 2026.

38. Gill R, Mohammed F, Badyal R, et al. High-resolution structure of myo-inositol monophosphatase, the putative target of lithium therapy. Acta Crystallogr D Biol Crystallogr. 2005;61(Pt 5):545–555. doi:10.1107/S0907444905004038.

39. Huang YH, Said N, Loll B, Wahl MC. Structural basis for the function of SuhB as a transcription factor in ribosomal RNA synthesis. Nucleic Acids Res. 2019;47(12):6488–6503. doi:10.1093/nar/gkz290.

40. Brown AK, Meng G, Ghadbane H, et al. Dimerization of inositol monophosphatase Mycobacterium tuberculosis SuhB is not constitutive, but induced by binding of the activator Mg2+. BMC Struct Biol. 2007;7:55. Published 2007 Aug 28. doi:10.1186/1472-6807-7-55.

41. Fujimoto S, Okano I, Tanaka Y, et al. Zinc-ion-dependent acid phosphatase exhibits magnesium-ion-dependent myo-inositol-1-phosphatase activity. Biol Pharm Bull. 1996;19(6):882–885. doi:10.1248/bpb.19.882.

42. Tiganis T. Protein tyrosine phosphatases: dephosphorylating the epidermal growth factor receptor. IUBMB Life. 2002;53(1):3–14. doi:10.1080/15216540210811.

43. Whitmore SE, Lamont RJ. Tyrosine phosphorylation and bacterial virulence. Int J Oral Sci. 2012;4(1):1–6. doi:10.1038/ijos.2012.6.

44. Yang Y, Liu J, Clarke BR, et al. The molecular basis of regulation of bacterial capsule assembly by Wzc. Nat Commun. 2021;12(1):4349. Published 2021 Jul 16. doi:10.1038/s41467-021-24652-1.

