## Supplementary Figures for "Zn²⁺-dependent substrate expansion of a *Klebsiella pneumoniae* Inositol monophosphatase reveals tyrosine phosphatase like activity"

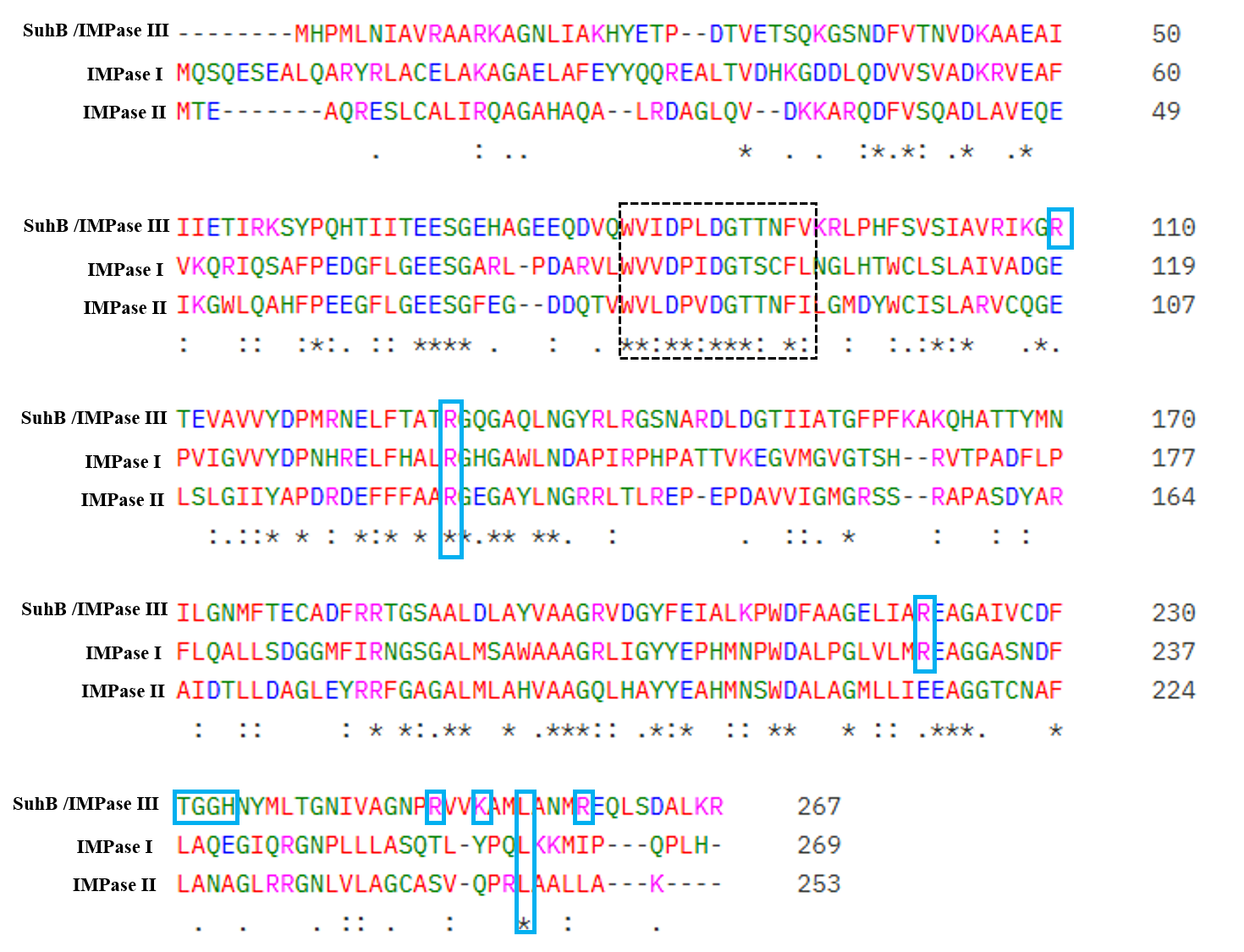
**SUPPLEMENTARY DATA**

**Fig. S1. Amino acid sequence alignment of IMPases from *Klebsiella pneumoniae*.** The **black box** highlights the conserved active-site region involved in metal binding and catalysis, whereas the **blue boxes** indicate residues corresponding to the **AR2-interaction region of SuhB**, highlighting sequence differences among the *K. pneumoniae* IMPases.

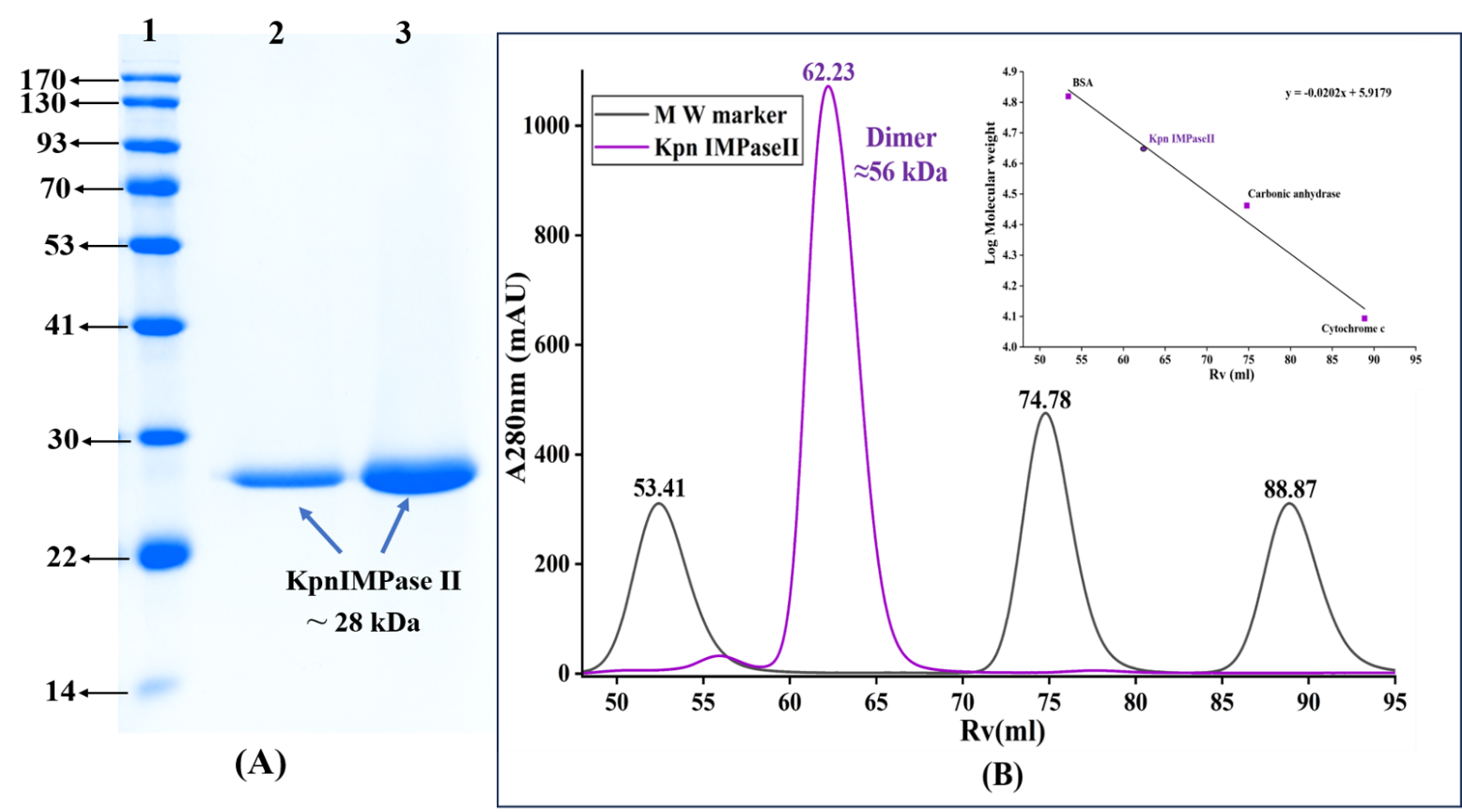

**Fig. S2. Purification and oligomeric characterization of KpnIMPase II:**
**(A)** SDS–PAGE (12%) analysis of KpnIMPase II purification, lane 1 - molecular-weight marker (kDa); lane 2 - KpnIMPase II after Ni–NTA immobilized metal affinity chromatography (IMAC); lane 3 - pooled KpnIMPase II fraction obtained after size-exclusion chromatography (SEC). KpnIMPase II migrated at an apparent molecular mass of approximately **28 kDa**. **(B)** SEC profile of KpnIMPase II following Ni–NTA IMAC purification. KpnIMPase II eluted at **62.23 mL**, corresponding to an apparent molecular mass of approximately **56 kDa** based on the SEC calibration curve (inset), consistent with a **dimeric state in solution**. The inset shows the calibration curve generated using the indicated molecular-weight standards.

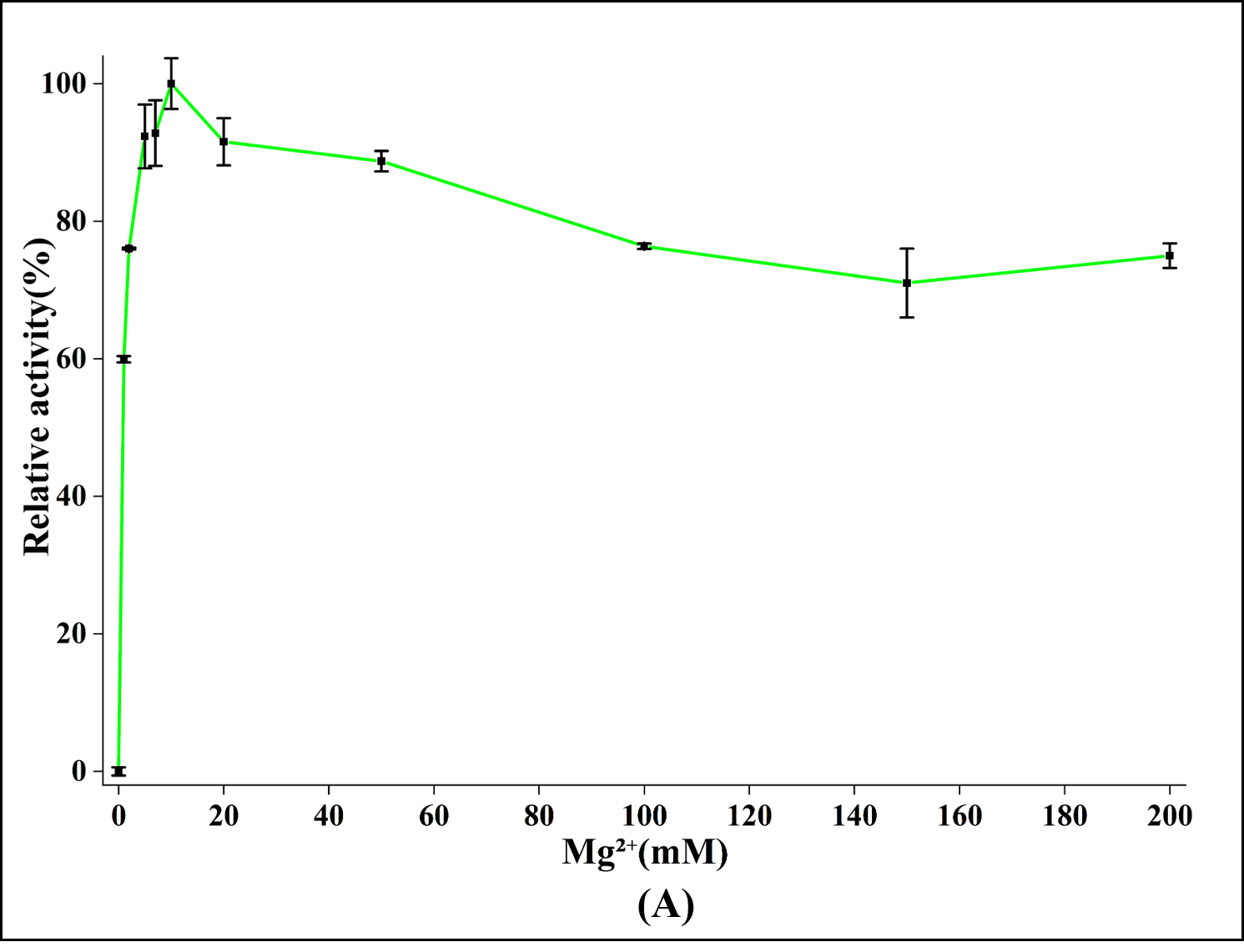

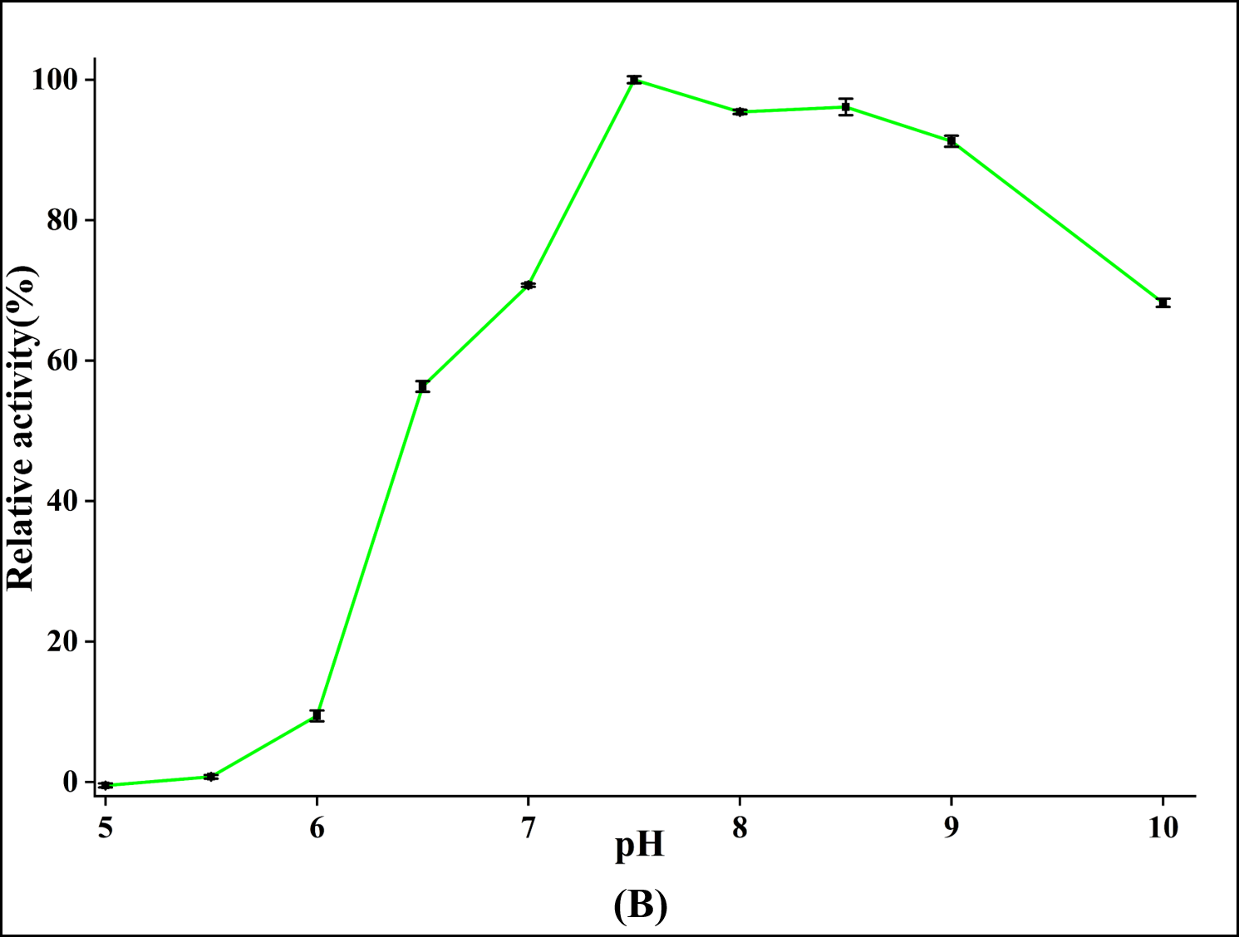

**Figure S3. Mg²⁺-dependent IPD hydrolysis by KpnIMPase II.**
**(A)** Mg²⁺ concentration dependence of IPD hydrolysis. **(B)** pH dependence of Mg²⁺-dependent IPD hydrolysis, with maximum activity observed at approximately pH 7.5. Relative activity is expressed as a percentage of the maximum activity.

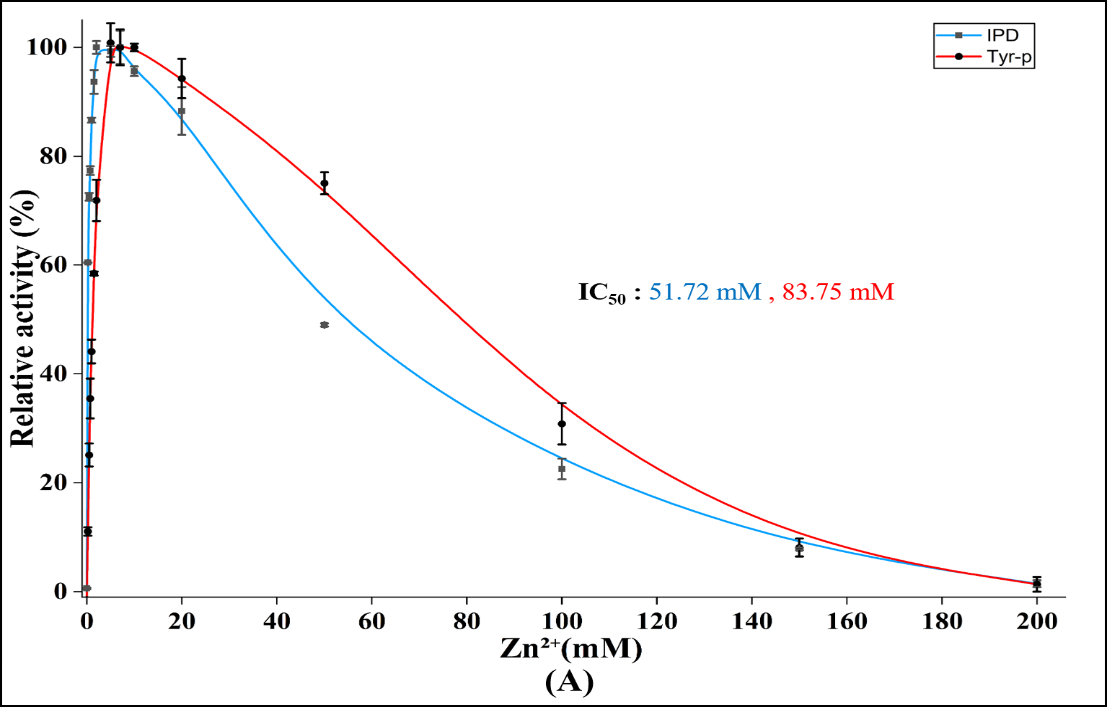

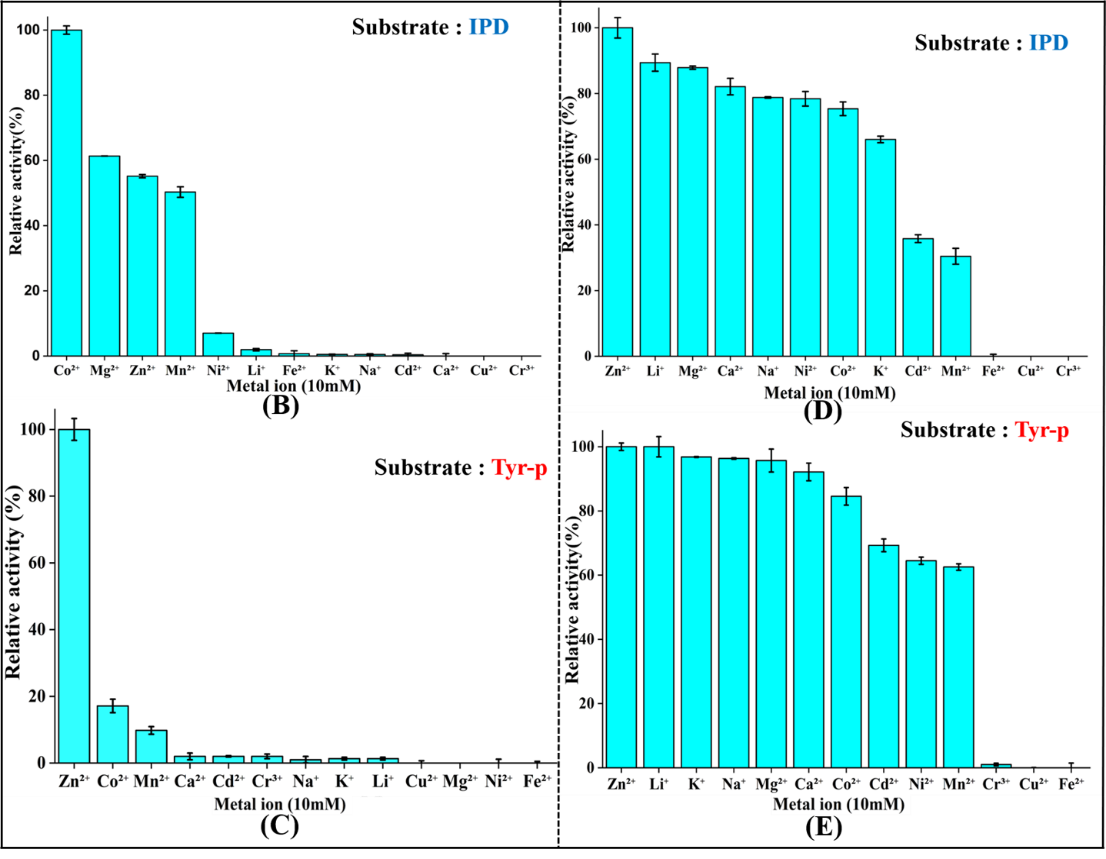

**Fig. S4. Effect of Zn²⁺ and other metal ions on KpnIMPase II activity. (A)** Inhibition of IPD and Tyr-P hydrolysis at high Zn²⁺ concentrations. IC₅₀ values were 51.72 mM and 83.75 mM for IPD and Tyr-P, respectively. **(B)** Activation of KpnIMPase II-mediated IPD hydrolysis by different metal ions. **(C)** Activation of KpnIMPase II-mediated Tyr-P hydrolysis by different metal ions. **(D)** Inhibition of Zn²⁺-dependent IPD hydrolysis by different metal ions. **(E)** Inhibition of Zn²⁺-dependent Tyr-P hydrolysis by different metal ions. All experiments were performed at pH 6.5, and data are presented as mean ± SD (n = 3).

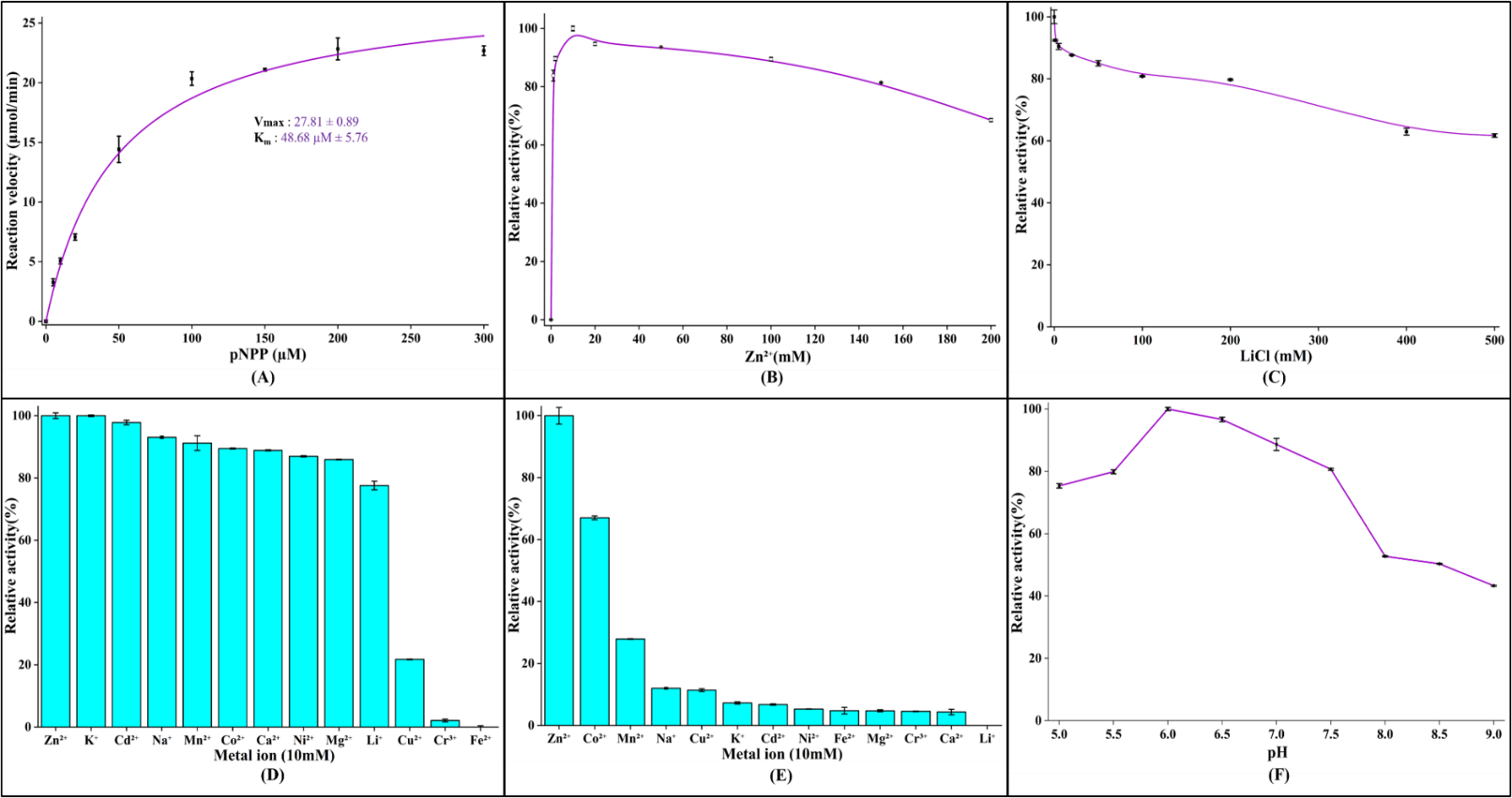

**Fig. S5. Zn²⁺-dependent catalytic characterization of pNPP hydrolysis by KpnIMPase II.** (A) Steady-state kinetics of pNPP hydrolysis under optimized Zn²⁺ conditions. The data were fitted to the Michaelis–Menten equation. (B) Effect of Zn²⁺ concentration on pNPP hydrolysis. (C) Effect of LiCl concentration on Zn²⁺-dependent pNPP hydrolysis. (D) Substitution of Zn²⁺ by different metal ions in pNPP hydrolysis. (E) Activation of pNPP hydrolysis by different metal ions, with Zn²⁺ as the reference. (F) Effect of pH on pNPP hydrolysis. Relative activity is expressed as a percentage of the maximum activity. Assays in panels A–E were performed at pH 6.5. Data are presented as mean ± SD (n = 3).

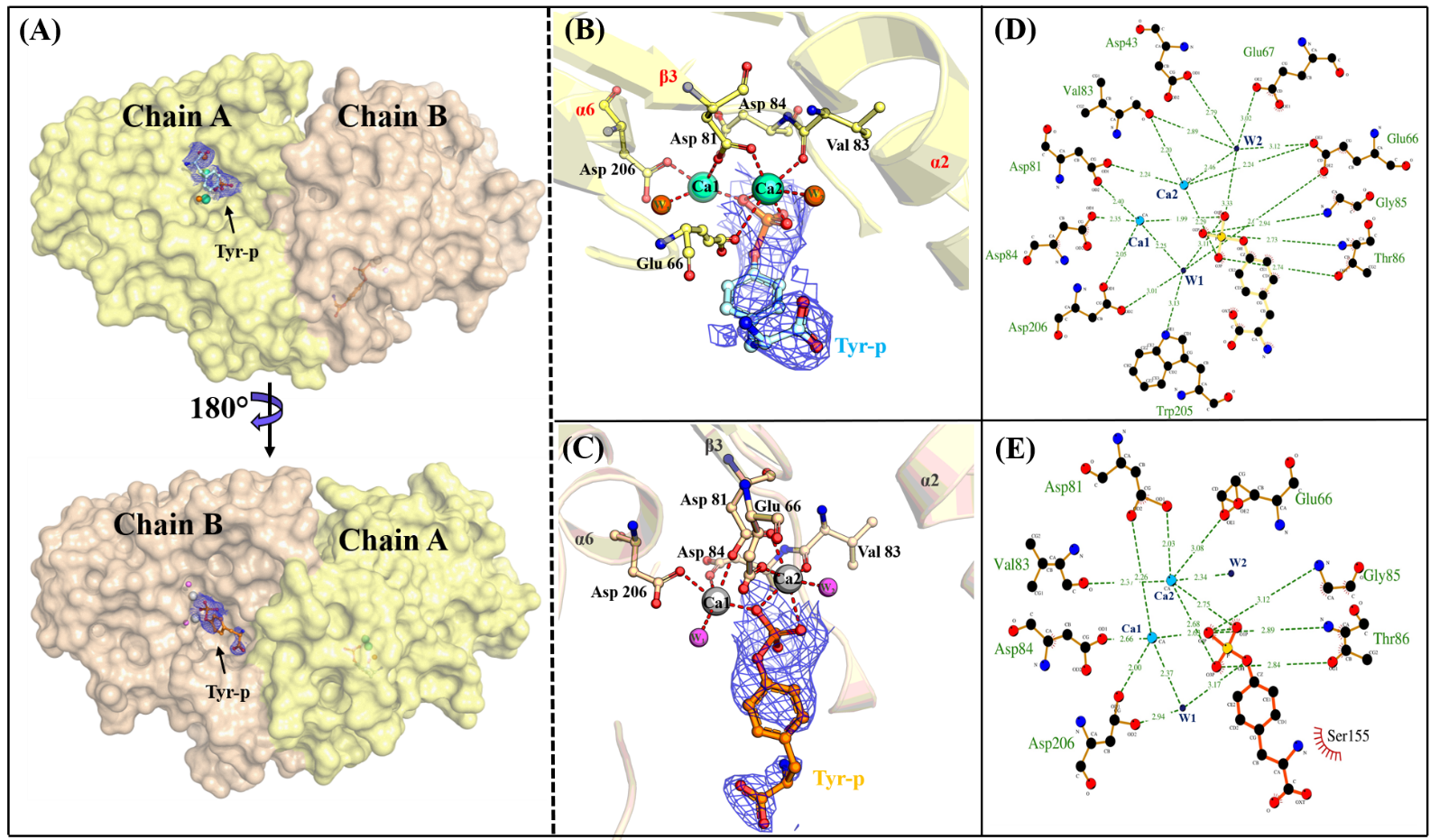

**Fig. S6. Structural basis of Tyr-p binding by KpnIMPase II.(A)** Molecular surface representation of the dimeric Tyr-p bound KpnIMPase II crystal structure (PDB ID: 27DO; 2.50 Å resolution), showing Chain A (Pale yellow) and Chain B (Wheat). Tyr-p molecules bound at the active sites of both chains are indicated. **(B, C)** Close-up views of the Tyr-P-binding pockets in Chains A and B, respectively, showing Tyr-P, active-site residues, Ca²⁺ ions, and water molecules. The 2mFo−DFc electron-density map surrounding Tyr-P is displayed as a blue mesh contoured at 0.75σ Chains A and B, respectively.**(D, E)** Two-dimensional interaction diagrams of Tyr-p bound in Chains A and B, respectively, illustrating hydrogen-bonding and metal-mediated interactions with active-site residues, Ca²⁺ ions, and water molecules.

**Fig. S7: (A)** Superposition of Chain A of KpnIMPase II crystal structures in complex with IPD, Tyr-p, and pNPP. The **IPD bound structure (PDB ID: 44LX; 2.76 Å)** is shown in **pale green**, the **Tyr-p bound structure (PDB ID: 26ZP; 2.00 Å)** in **light pink**, and the **pNPP bound structure (PDB ID: 27DJ; 2.28 Å)** in **wheat**. IPD, Tyr-p, and pNPP are shown in **yellow, grey80, and purple**, respectively. The two Ca²⁺ ions associated with the structures are shown in **lime (44LX), blue (26ZP), and brown (27DJ)**, while the corresponding ordered water molecules are shown in **wheat (44LX), red (26ZP), and cyan (27DJ)**. Conserved active-site residues involved in ligand binding and metal coordination are shown to illustrate the preservation of the catalytic architecture across the three ligand-bound structures.
**(B)** Superposition of Chain B of KpnIMPase II crystal structures in complex with IPD, Tyr-p, and glycerol. The **IPD-bound structure (PDB ID: 44LX; 2.76 Å)** is shown in **salmon**, the **Tyr-p bound structure (PDB ID: 26ZP; 2.00 Å)** in **pale cyan**, and the **pNPP unbound structure (PDB ID: 27DJ; 2.28 Å)** in **grey80**. IPD, Tyr-p, and glycerol are shown in **cyan, blue, and wheat**, respectively. **In Chain B of 27DJ, glycerol is observed instead of pNPP, consistent with the closed conformation of the mobile loop that prevents pNPP binding.** The two Ca²⁺ ions associated with the structures are shown in **sky blue (44LX), red (26ZP), and yellow (27DJ)**, while the corresponding ordered water molecules are shown in **deep teal (44LX), orange (26ZP), and red (27DJ)**. Conserved active-site residues involved in ligand binding and metal coordination are shown to illustrate the preservation of the catalytic architecture across the three structures.

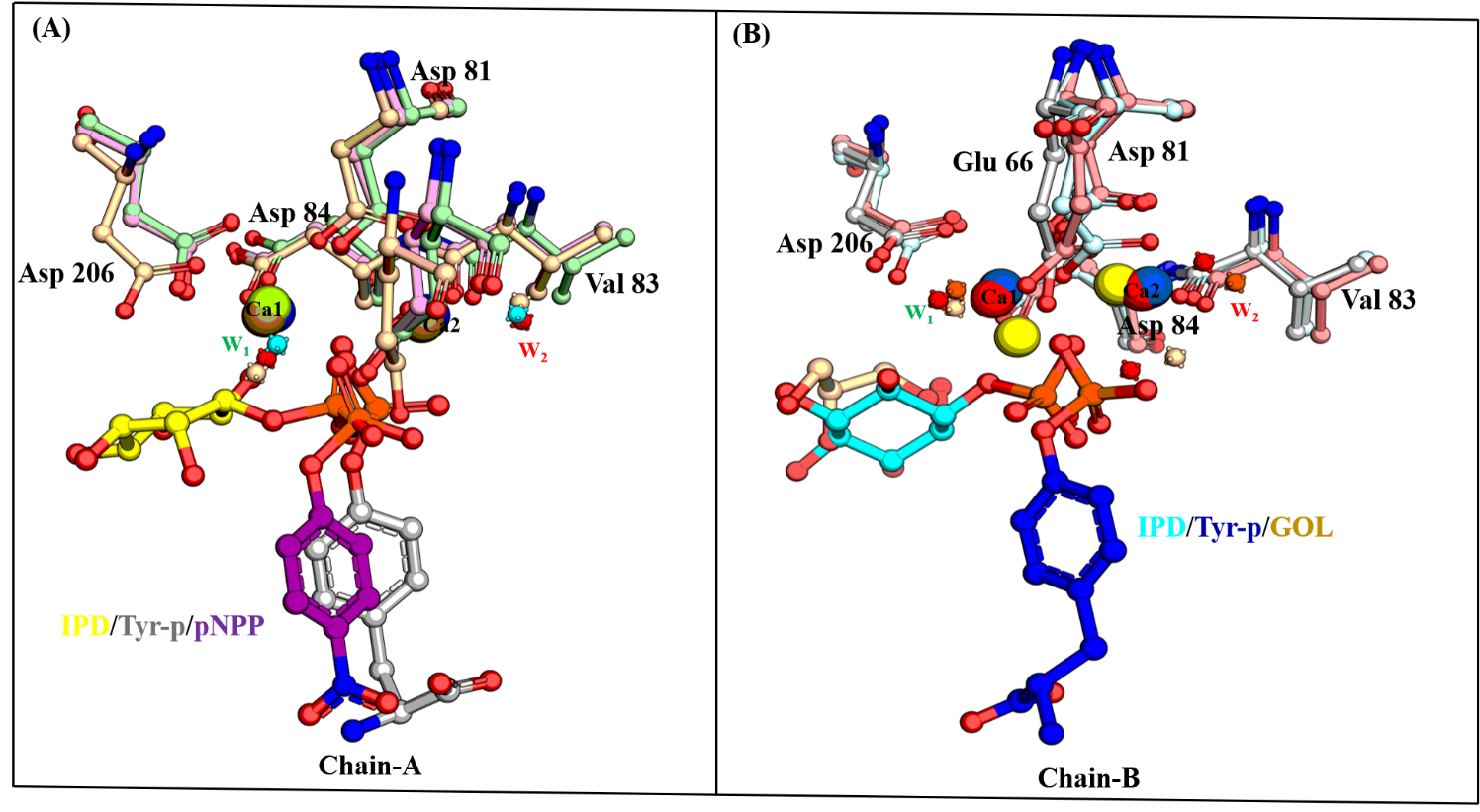
